# The Sigma-2 receptor/TMEM97 contributes to resolution of inflammatory pain in the sensory neurons

**DOI:** 10.64898/2026.12.14.773159

**Authors:** Veronica M. Hong, Zubab H. Syed, Bhavya A. Jaiswal, Khadijah Mazhar, Avaneesh D. Rade, Tarik Ehsan, Nikhil N. Inturi, Mursal Hussein, Raehum Paik, Jami L. Saloman, Daniel J. Liebl, Muhammad Saad Yousuf, Stephen F. Martin, Theodore J. Price, Benedict J. Kolber

## Abstract

The Sigma-2 receptor/TMEM97 (σ2/TMEM97) was pharmacologically identified over 40 years ago but its role in pain that has only recently begun to be explored. Pharmacological modulation of σ2/TMEM97 alters neuropathic and inflammatory pain-like behaviors in rodents highlighting its potential development as an analgesic target. However, the anatomical site(s) of the analgesic effects remain unresolved with potential for both central and peripheral nervous system effects established in the literature. Herein, we focused on the potential impact of σ2/TMEM97 in peripheral nociceptors. We combined studies of global and nociceptor-specific (Nav1.8^Cre/+^::*Tmem97*^flx/flx^) knockout mice to define the peripheral contribution of σ2/TMEM97 in inflammatory pain. Global and nociceptor-specific *Tmem97* deletion did not alter baseline mechanical, thermal, or cold sensitivity but selectively delayed resolution of inflammation-induced mechanical hypersensitivity without prolonging overt local inflammation. This effect was present in both sexes in global knockouts but largely restricted to males following nociceptor-specific deletion. In primary dorsal root ganglion (DRG) neurons, *Tmem97* loss selectively enhanced ATP-evoked calcium influx, altered AITC-evoked calcium influx and blunted menthol and histamine-evoked responses. *Tmem97* loss also impaired store-operated and ER-dependent calcium signaling. Bulk RNA-sequencing of nociceptor-specific knockout DRG revealed inflammation- and genotype-dependent transcriptional shifts toward reduced metabolic and mitochondrial gene expression and increased synaptic, ion channel, and cytoskeletal gene expression most pronounced in males. These results offer a possible molecular correlate for the persistent mechanical hypersensitivity observed in male knockout mice. Together, these findings support σ2/TMEM97 as a peripheral, nociceptor-intrinsic regulator of calcium homeostasis and transcriptional adaptation that is required for resolution of inflammatory pain, strengthening it as a plausible target for peripherally restricted, non-opioid analgesics.

## Introduction

Chronic pain affects over 50 million people in the United States, but current treatments primarily rely on NSAIDs and opioids, which have significant risks including addiction and side effects (1-4). Thus, there is an urgent need for safer, more effective non-opioid therapies and the search for new biological targets in pain management.

One emerging target is the Sigma-2 receptor/TMEM97 (σ2/TMEM97), known as transmembrane protein 97 (5-10). σ2/TMEM97 is present on both the plasma membrane and organelle membranes, including the endoplasmic reticulum (ER), mitochondria, and lysosome (11). It is known to play roles in cholesterol trafficking, calcium signaling, and cellular homeostasis (12-14). These biological properties have made σ2/TMEM97 of broad interest across disease contexts, with extensive study in cancer biology (11, 15-17) and neurodegenerative disease (18-21). Most prior literature has focused on the central role of σ2/TMEM97 in *in vivo* neurodegenerative disease and CNS disorder models, including Alzheimer’s disease, traumatic brain injury, and Huntington’s disease (18-24) as well as its association with systemic disease such as cancer with data largely from *in vitro* cell line studies (11, 15-17).

By contrast, its role in pain signaling has only begun to be understood. Most research has relied on pharmacological modulation with selective ligands, showing that these ligands can alleviate mechanical hypersensitivity in rodent models of neuropathic (6, 7, 9) and inflammatory pain (10). However, it remains unresolved where σ2/TMEM97 acts to produce effects with both central and peripheral sites of action proposed in the literature (6, 25). Identifying the anatomical site(s) at which σ2/TMEM97 modulates pain is therefore important steps for defining its endogenous function and for predicting how pharmacological modulation will affect pain.

We recently reported that these analgesic effects may, at least in part, be mediated through the peripheral nervous system (6). We showed that σ2/TMEM97 is expressed in both mouse and human dorsal root ganglion (DRG). We also showed that the σ2/TMEM97 ligand FEM-1689 inhibited the integrated stress response (ISR) as shown by decreased phosphorylation of eukaryotic initiation factor 2α (eIF2α) in mouse and human dorsal root ganglion (DRG) neurons. Nonetheless, a direct connection between this molecular effect in DRG and analgesic-like responses from mice treated with σ2/TMEM97 ligands has not been formally tested with sensory neuron-specific knockout or peripherally restricted TMEM97 modulators. Such information is important to guide the next generation of σ2/TMEM97-targeted therapeutics for pain as well as other conditions.

To address this question, we generated novel transgenic mouse models to dissect the role of σ2/TMEM97 in an inflammatory pain model, with a focus on a peripheral nociceptor-specific phenotype. We hypothesized that σ2/TMEM97 serves to promote pain resolution through a peripheral, nociceptor-specific process leading to the prediction that selective loss in nociceptors would lead to prolonged hypersensitivity in mice.

## Results

### Global deletion of *Tmem97* is associated with inflammation-induced persistent mechanical sensitivity

To evaluate the role of σ2/TMEM97’s role in inflammatory pain modulation, we compared pain-like behaviors in global *Tmem97* knockout (*Tmem97*^-/-^) and wildtype (WT) mice using a Complete Freund’s Adjuvant (CFA)-induced inflammatory pain model. Intraplantar injection of CFA (10 µL, 1 mg/mL) induced persistent mechanical hypersensitivity and paw guarding/limping behaviors, mimicking chronic inflammatory pain-like responses (**Figure 1**).

**Figure 1.**
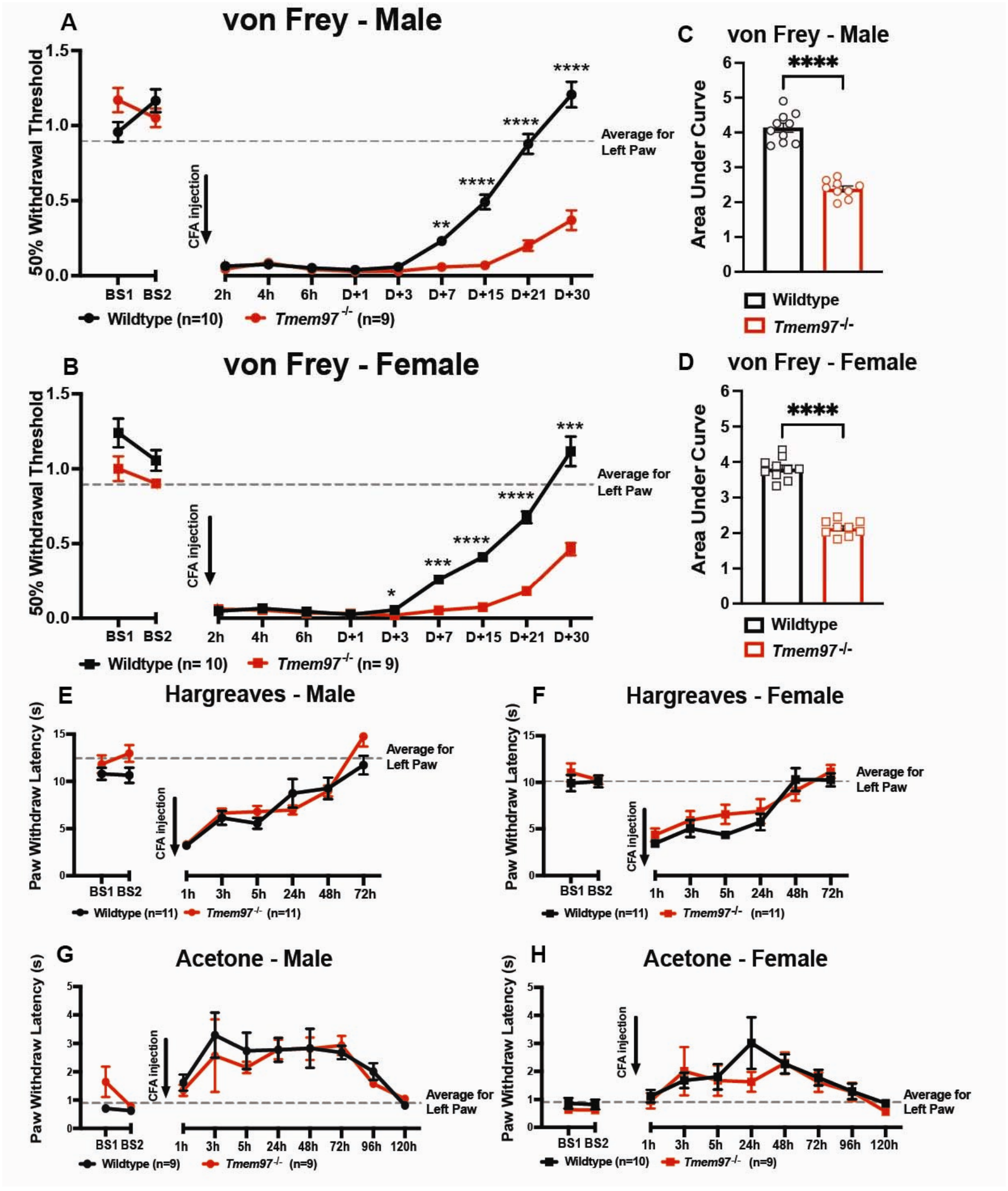
Mechanical, thermal, and cold sensitivity behaviors in WT and global *Tmem97* knockout (*Tmem97*^-/-^) mice. *Tmem97*^-/-^ mice show mechanical hypersensitivity in CFA-induced inflammatory pain model in **(A)** male and **(B)** females. The effect size for WT and *Tmem97*^-/-^ was calculated as area under curve (AUC) for **(C)** males and **(D)** females. No significant differences were observed between genotypes in **(E, F)** heat sensitivity or **(G, H)** cold sensitivity. [(A, B, E-H) Two-way ANOVA with Šídák’s multiple comparisons test; (C, D) unpaired t-test]. Values are mean ± SEM. *p < 0.05, **p < 0.01, ***p < 0.001, ****p < 0.0001.

Baseline mechanical sensitivity (von Frey assay) testing showed no genotype differences in male (**Figure 1A**) or female mice (**Figure 1B**). Post-CFA, both sexes exhibited significant time-dependent hypersensitivity (males: *F_(3.840,65.28)_=180.6; ****p<0.0001*; females: *F_(3.042,51.72)_=185.1; ****p<0.0001*), with pronounced effects at 2 hours (****p < 0.0001). During resolution of sensitivity, genotype differences emerged (males: *F_(1,17)_=102.3; ****p<0.0001*; females: *F_(1,17)_=123.6; ****p<0.0001*). WT mice returned to baseline by 30 days, whereas *Tmem97^-/-^* knockout mice retained markedly reduced withdrawal thresholds at that point (approximately 30% of the WT threshold). Effect size quantified by the area under the curve (AUC) confirmed genotype-specific responses in both sexes (**Figures 1C-D**).

Interestingly, *Tmem97* knockout hypersensitivity was specific to mechanical stimuli. No genotype effects were observed in heat (**Figure 1E** and **1F**) or cold sensitivity assays (**Figure 1G** and **1H**). Thermal plantar testing revealed time-dependent heat hypersensitivity (males: *F_(7,140)_=44.13; ****p<0.0001*; females: *F_(7,140)_=24.99; ****p<0.0001*) and a time × genotype interaction in males (*F_(7,140)_=2.211; *p=0.0368*). Acetone cold sensitivity testing showed only time-dependent cold sensitivity (males: *F_(7,140)_=44.13; ****p<0.0001*; females: *F_(7,140)_=24.99; ****p<0.0001*), with no genotype effects.

In addition to behavioral measures, we assessed local inflammation following intraplantar CFA injection, which is typically characterized by increased paw redness and heat during the acute inflammatory state. We examined whether inflammation persisted longer than usual due to *Tmem97* loss by measuring paw temperature with forward-looking infrared (FLIR) thermal imaging. Representative images showed that baseline paw temperature averaged around 24°C (mean ± 2°C), peaked at 33°C (mean ± 2°C), and returned to baseline within a week, with no further changes up to 30 days (**Supplemental Figure 1A**). When effect size was calculated as area under the curve, there was no significant difference between genotypes in either males (**Supplemental Figure 1B**) or females (**Supplemental Figure 1C**). Even after inflammation resolved, peripheral sensitization persisted for up to a month, suggesting that the mechanical hypersensitivity observed with *Tmem97* loss is primarily driven by neuronal mechanisms rather than prolonged neurogenic inflammation.

### *Tmem97* is expressed across DRG neuronal populations and is absent in peripheral afferents of *Tmem97^-/-^* mouse DRG neurons

To explore the potential anatomical specificity of the effects seen in global KO mice, we next explored a hypothesis that σ2/TMEM97 in the periphery was the driver of our observed effects in inflammatory pain. While prior work validated *Tmem97* deletion in the brain of global *Tmem97* knockout (*Tmem97*^-/-^) mice using *in situ* hybridization (ISH) (25), confirmation of deletion in the peripheral nervous system has not been reported. We performed ISH on lumbar 4-5 (L4-L5) DRGs, which innervate the paw and mediate sensory input. Consistent with prior findings (6), WT DRGs exhibited low but ubiquitous *Tmem97* mRNA expression across both neuronal (βIII-tubulin^+^) and non-neuronal (βIII-tubulin^-^) populations, including Nav1.8 expressing (*Scn10a*^+^) nociceptors, as shown at low magnification (**Figure 2A, 2C**). *Tmem97*^-/-^ DRGs showed no detectable signal at both magnifications (**Figure 2B, 2D**) consistent with loss of *Tmem97* expression in peripheral afferents.

**Figure 2.**
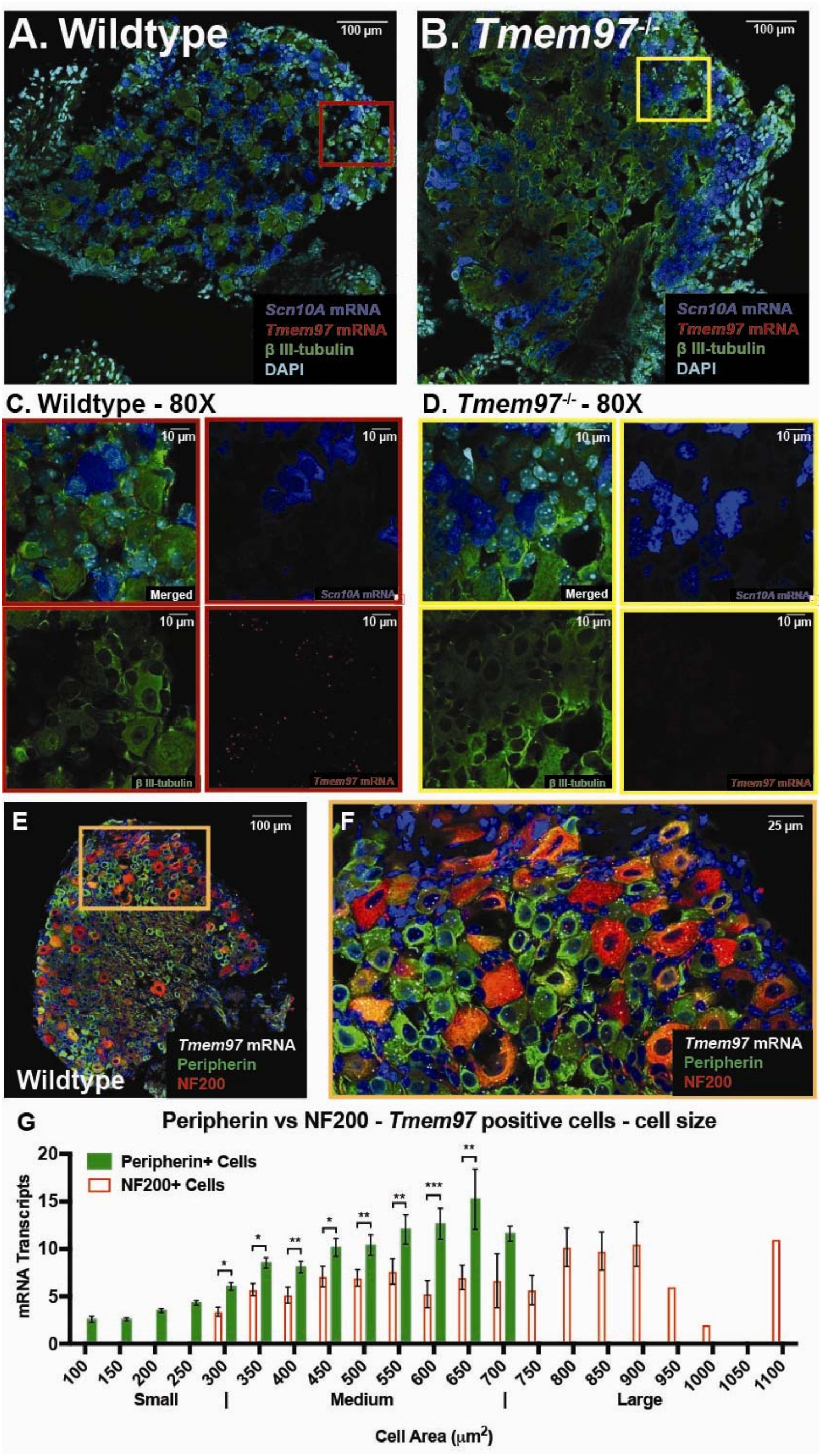
Validation of *Tmem97* deletion in *Tmem97*^-/-^ mice and characterization of *Tmem97* expression in lumbar DRGs. Representative image of **(A)** WT DRGs show low baseline *Tmem97* expression (red) in βIII-tubulin+ sensory neurons (green) and *Scn10a*+ nociceptors (blue) using *in situ* hybridization RNAScope followed by immunohistochemistry. **(B)** *Tmem97*^-/-^ DRGs exhibit complete absence of *Tmem97* mRNA across all cell types, validating the transgenic *Tmem97* knockout mouse line. Full DRG specimens were captured at 40X magnification **(A, B)** and the zoomed views of the boxed regions were acquired at 40X magnification with an additional 2X zoom in A and B, respectively **(C, D)**. The entire image was reconstructed via mosaic imaging. Dual RNAscope (*Tmem97* mRNA, red) and immunohistochemistry (IHC) for neuronal markers using NF200 for large, myelinated neurons and peripherin for small unmyelinated neurons was performed in lumbar DRGs. **(E)** Representative image showing *Tmem97* expression in NF200+ neurons and peripherin+ neurons with **(F)** zoomed region at 60X. **(G)** *Tmem97* expression across NF200+ and peripherin+ cells stratified by neuronal size show higher expression in medium size cells. For analysis, 3 sections of male mice (n=2) L4 and L5 DRGs were used. [One-way ANOVA with Tukey’s multiple comparisons] Values are mean ± SEM. *p < 0.05, **p < 0.01, ***p < 0.001.

Combination of ISH (*Tmem97*) and immunohistochemistry (IHC) (NF200/peripherin) revealed expression across both large-diameter (NF200^+^) and small/medium-diameter (peripherin^+^) neurons (**Figure 2E, 2F**). We found higher *Tmem97* expression in medium-sized peripherin^+^ neurons compared to NF200^+^ neurons of the same size across size-stratified bins (*F_(1, 448)_ = 50.37; ****p < 0.0001*) with no cell size-type interaction (**Figure 2G**). These findings confirm *Tmem97* deletion in peripheral afferents of *Tmem97*^-/-^ mice and establish broad expression across both large- and small-diameter sensory neuron populations in WT DRGs.

### *Tmem97* deletion differentially modulates ATP- and stimulus-evoked calcium changes in DRG neurons

Given that calcium signaling in sensory neurons is one of the key drivers of nociceptor sensitization and inflammatory pain (26-30) and that σ2/TMEM97 has been implicated in intracellular calcium regulation and ISR signaling (6, 31), we next asked whether *Tmem97* loss alters stimulus-evoked calcium changes in DRG neurons. Because *Tmem97*^-/-^ mice show normal mechanical thresholds at baseline but develop persistent hypersensitivity after CFA without prolonged peripheral inflammation, these experiments were completed to test whether *Tmem97* contributes to constitutive calcium modulation that could predispose nociceptors to abnormal responses when injury-relevant pathways are engaged. To address this question, we performed constellation pharmacology experiments using various chemical stimuli on primary DRG cultures from WT and *Tmem97*^/^ mice. The stimuli included nociceptor agonists such as allyl isothiocyanate (AITC), ATP, menthol, histamine, and caffeine that are known to activate specific pain-relevant sensory channels at different concentrations. “Calcium responses” refer to the magnitude of the chemical stimuli-evoked change in baseline-normalized fluorescence (ΔF/F□), quantified as the area under the curve.

Primary *Tmem97*^-/-^ DRG neurons exhibited stimulus-specific calcium dynamics, suggesting that *Tmem97* is involved in divergent calcium signaling pathways. ATP-gated P2X3-containing receptors are enriched in small- and medium-diameter DRG neurons, including nociceptor populations that commonly express *Scn10a* (Nav1.8) (32, 33). We observed that *Tmem97*^-/-^ primary DRG neurons showed an increased calcium response peak magnitude compared with WT at 50 μM ATP, but not at lower doses of 10 μM or 25 μM (**Figure 3A**, *F_(7,4640)_=197.9; ****p<0.0001*). At 50 μM ATP, there was a statistically significant increase in the calcium in *Tmem97*^-/-^ DRG neurons (**Figure 3B**, **p<0.0001), as illustrated by representative increases in the calcium response at different ATP concentrations for WT and *Tmem97*^-/-^ DRG (**Figure 3C**). Together, these findings indicate that loss of *Tmem97* selectively increases the calcium response to 50 μM ATP concentrations in naive DRG neurons.

**Figure 3.**
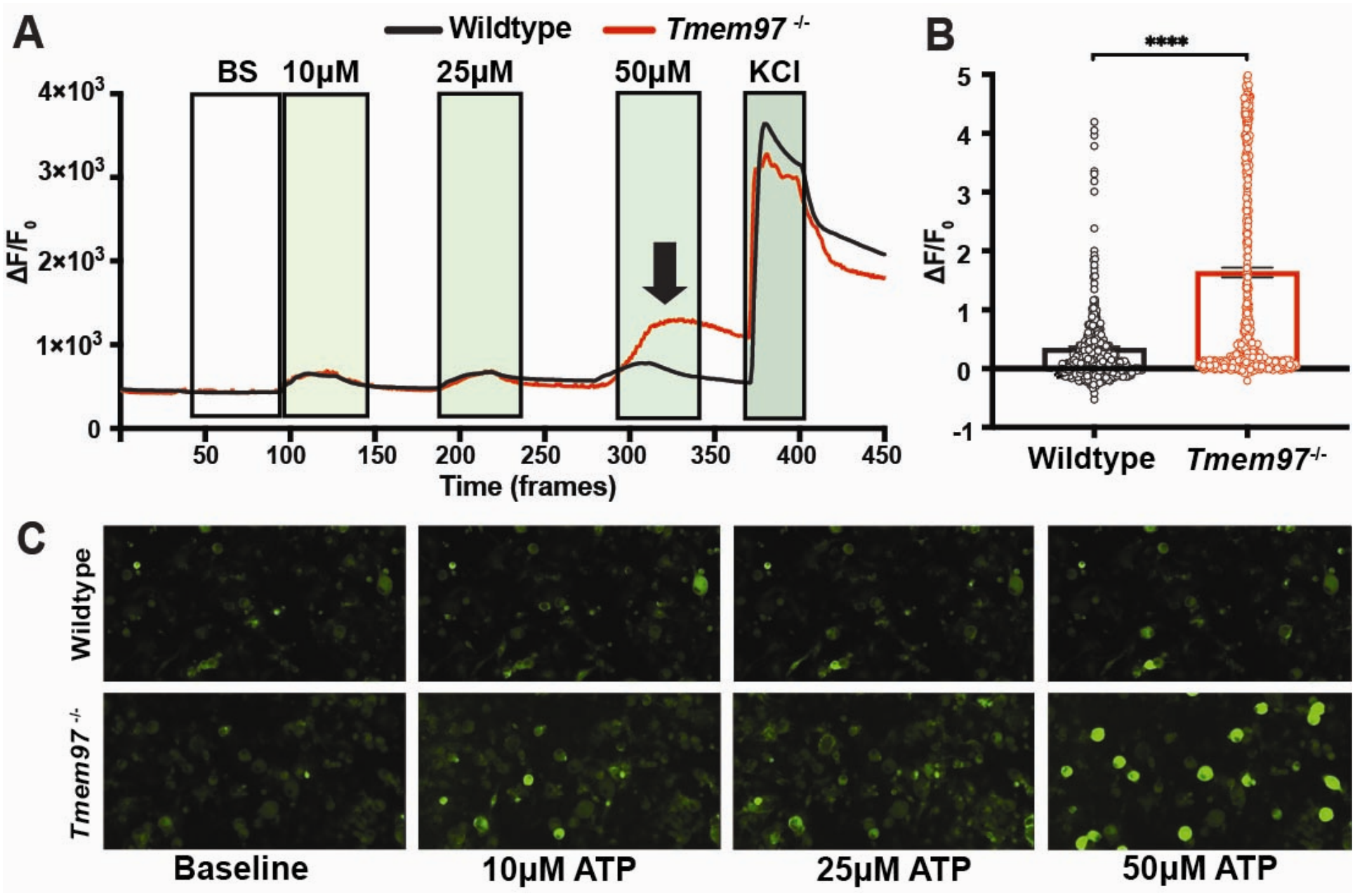
TMEM97 global knockout mice show enhanced sensory neuron response to ATP treatment. **(A)** Representative trace of WT and *Tmem97*^-/-^ DRG in response to different concentration of ATP and 60 mM KCl is shown with red arrow, indicating the difference at 50μM of ATP. **(B)** A significant difference between WT and *Tmem97*^-/-^ was observed for ATP stimulated calcium increase at 50 μM. **(C)** Representative image shows a change in fluorescence intensity for WT and *Tmem97*^-/-^ DRG neurons at different concentration of ATP taken at 10X. [(B) unpaired t-test]. BS = baseline. Values are mean +/- SEM, Significant difference ****p<0.0001.

Interestingly, we found that loss of *Tmem97* was associated with altered calcium responses to other agonists, such as AITC, menthol, histamine, and caffeine. In *Tmem97*^/^ DRG neurons, the calcium response to AITC varied depending on concentration, showing both decreases and increases across the tested range. Specifically, the AITC-induced calcium response was markedly reduced at 50 μM, showed a slight reduction at 100 μM, and was slightly elevated at 300 μM (**Figure 4A**). This pattern may suggest a cell-type-specific *Tmem97*-associated calcium dynamic, as AITC has been reported to activate capsaicin-sensitive TRPV1 channels in addition to TRPA1, including in *Trpa1*-null sensory neurons (34, 35), although the relative contribution of the two channels remains debated (36). Similarly, *Tmem97*^-/-^ DRG neurons showed reduced calcium responses when challenged with menthol and histamine across a range of concentrations. In WT primary DRG, the menthol-evoked calcium response increased proportionally with concentration at 50 μM, 100 μM, and 250 μM (**Figure 4B**), whereas almost no change in calcium was observed in *Tmem97*^-/-^ DRG neurons. Likewise, the histamine-evoked calcium response increased with concentration in WT neurons (10 μM, 50 μM, 100 μM) but was absent in *Tmem97*^-/-^ DRG neurons (**Figure 4C**). To assess basal ER calcium storage, we used 20mM caffeine to induce substantial calcium release through ryanodine receptors (RyRs). *Tmem97*^-/-^ DRG neurons showed a small but statistically significant increase in intracellular calcium release compared to WT in response to 20 mM caffeine (**Figure 4D**).

**Figure 4.**
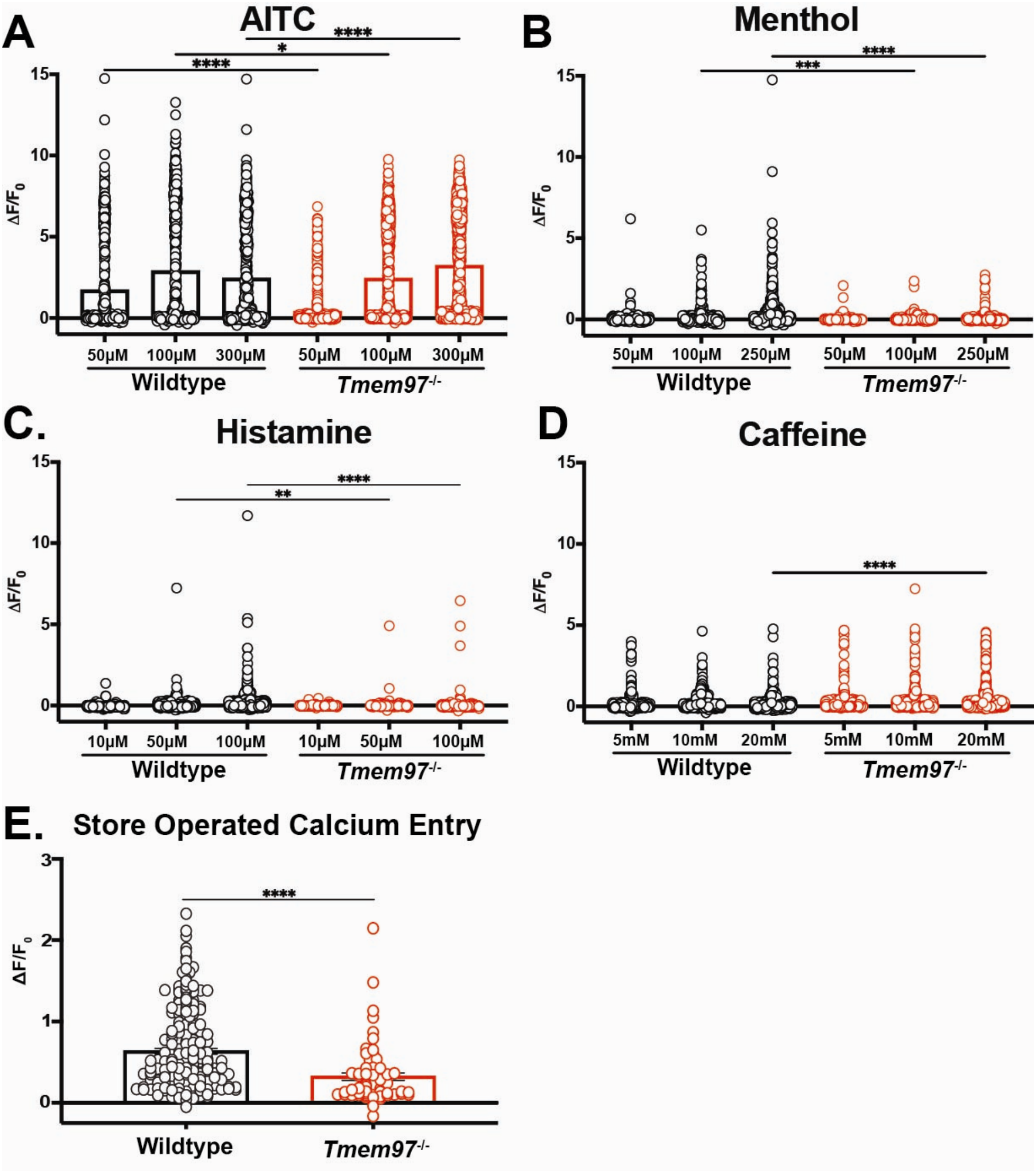
Calcium signaling is altered in cultured primary DRG neurons from WT and *Tmem97*^-/-^ mice. **(A)** When stimulated with AITC (TRPA1 agonist), *Tmem97*^-/-^ neurons showed a significantly decreased calcium at 50 µM. Similarly, **(B)** menthol (TRPM8 agonist) and **(C)** histamine showed a decreased calcium response in *Tmem97*^-/-^ neurons. **(D)** Caffeine induced a greater calcium response in *Tmem97*^-/-^ neurons than WT at 20 mM, indicating preserved or elevated ER calcium content. **(E)** Following thapsigargin-induced store depletion, *Tmem97*^-/-^ neurons showed diminished Ca²⁺ entry upon restoration of extracellular Ca²⁺ (Store operated calcium entry (SOCE)). [(A, B, C, D) Two-way ANOVA with Šídák’s multiple comparisons, (E) unpaired t-test]. Values are mean ± SEM. *p < 0.05, **p < 0.01, ***p < 0.001, ****p < 0.0001.

We also examined whether *Tmem97* regulates store-operated calcium entry (SOCE), a pathway activated by ER calcium depletion that leads to extracellular calcium influx and replenishment of intracellular calcium stores (37, 38). Previous studies have shown that targeting σ2/TMEM97 with the drug FEM-1689 may alleviate neuropathic pain by interfering with the ISR, including ER stress-associated signaling (6). Because ER-stress signaling can modulate SOCE through an IRE1-STIM1 interaction in other cell types (39), we examined whether loss of *Tmem97* altered SOCE in DRG neurons. The SOCE response induced by 5μM thapsigargin in calcium-free recording solution was decreased in *Tmem97*^-/-^ DRG neurons (**Figure 4D**). These differential SOCE responses between WT and *Tmem97*^-/-^ DRG neurons may arise from impaired ER calcium buffering capacity caused by *Tmem97* loss, rather than direct physical interaction between *Tmem97* and SOCE-associated channels.

Overall, these findings indicate that σ2/TMEM97 normally regulates ATP-gated calcium influx mostly while affecting other stimulus-gated and ER-dependent calcium signaling, such that its loss produces a broad dysregulated calcium landscape that could favor persistent nociceptor activation in inflammatory states. Because ATP modulation of calcium signaling is concentrated in *Scn10a* nociceptors and *Tmem97* is broadly expressed in this population, we tested whether selective deletion of *Tmem97* in Nav1.8^+^ DRG neurons was sufficient to drive the delayed resolution of inflammatory mechanical pain observed in the global *Tmem97* knockout mice.

### Nociceptor-specific deletion of *Tmem97* in Nav1.8-expressing DRG from ***Nav1.8^Cre/+^*::*Tmem97^flx/flx^* mice**

Nociceptors serve as primary transmitters of noxious input and *Scn10a*, which encodes Nav1.8 channels, is expressed in a broad population of these neurons (40, 41). To determine whether *Tmem97* loss specifically in Nav1.8-expressing nociceptors is sufficient to alter inflammatory pain resolution, we generated Cre-dependent *Tmem97* LoxP-flanked mice (*Tmem97*^flx/flx^) (**Supplemental Figure 2A**). The *Tmem97*^flx/flx^ line was validated using PCR analysis (**Supplemental Figure 2B**) and Sanger sequencing (**Supplemental Figure 2C**), then crossed with Nav1.8^Cre/+^ mice (42) to study nociceptor-specific *Tmem97* function.

ISH confirmed nociceptor-specific *Tmem97* mRNA deletion in Nav1.8^Cre/+^::*Tmem97*^flx/flx^ DRGs (**Figure 5C-D**) versus control mice (Nav1.8^Cre/+^::*Tmem97*^+/+^) (**Figure 5A-B**). High-magnification imaging revealed near-complete *Tmem97* deletion in *Scn10a*+ neurons, with rare residual expression likely reflecting incomplete Cre-loxP recombination efficiency.

**Figure 5.**
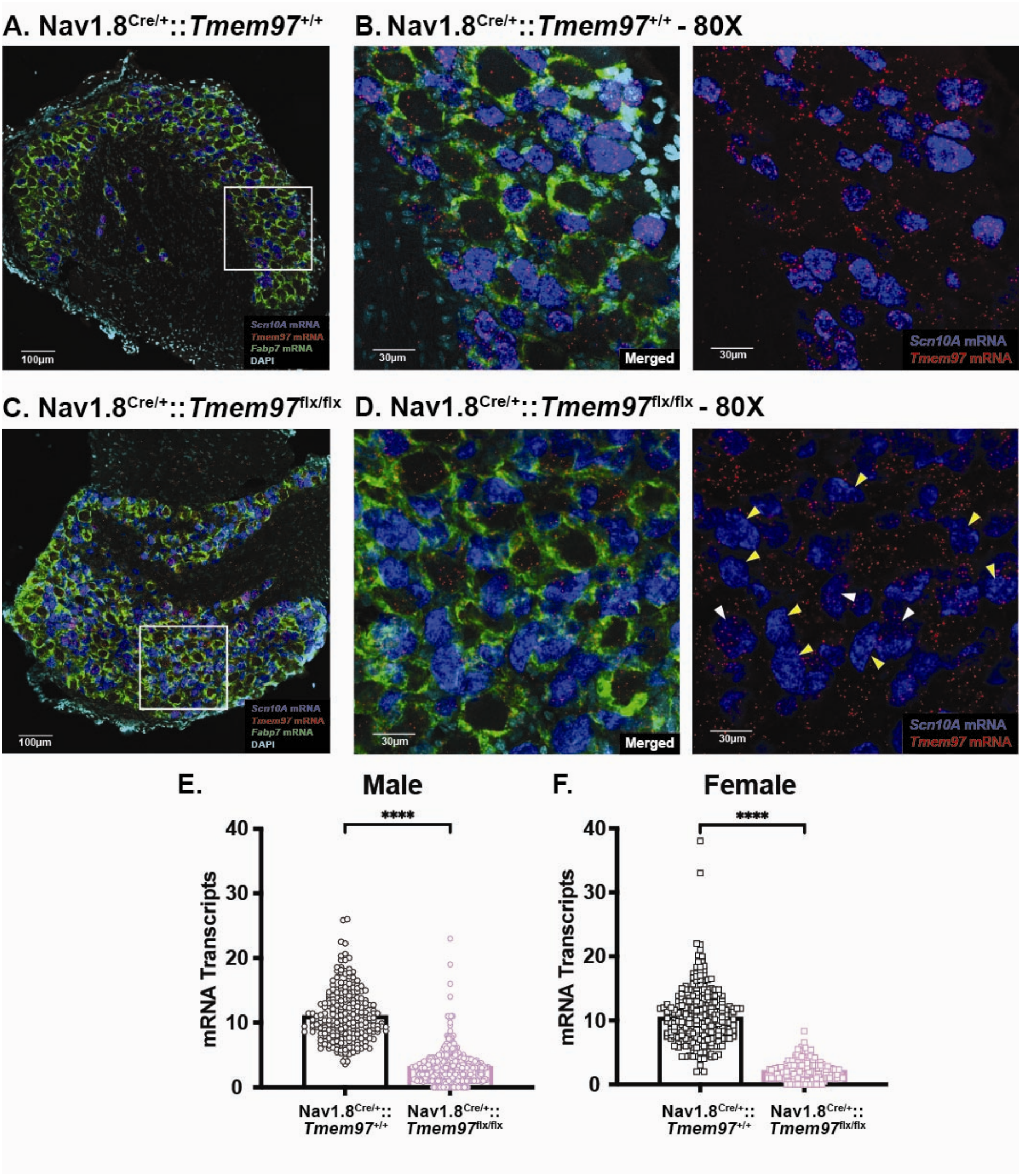
Validation of nociceptor-specific deletion of *Tmem97* in Nav1.8^Cre/+^::*Tmem97*^flx/flx^ DRGs. RNAScope ISH for *Tmem97* (red), *Scn10a* (Nav1.8, blue), and *Fabp7* (satellite glial cell marker, green) in lumbar DRGs from **(A)** Nav1.8^Cre/+^::*Tmem97*^+/+^ control and **(C)** Nav1.8^Cre/+^::*Tmem97*^flx/flx^ mice. Entire DRGs were captured at 40X magnification and reconstructed via mosaic imaging. **(B, D)** Boxed regions of interest from **(A)** and **(C)**, respectively, acquired at 40X magnification with an additional 2X zoom (80X). Near-complete loss of *Tmem97* in *Scn10a*^+^ nociceptors is indicated by yellow arrows and rare residual *Tmem97* signal (white arrows) likely reflects incomplete Cre-loxP recombination. **(E, F)** Analysis of *Tmem97* mRNA expression in *Scn10a*^+^ cells shows a significant difference between genotypes in **(E)** male and **(F)** female mice. For analysis of each cell as a unit, 3–4 sections of L3 and L4 DRGs from male (n=2) and female (n=2) mice were used. [Unpaired t-test] Values are mean ± SEM. ****p < 0.0001.

Quantification across 3-4 sections/mouse (2 males and 2 females) showed significant *Tmem97* reduction in *Scn10a*+ neurons (****p < 0.0001; **Figure 5E-F**).

### Nociceptor-specific deletion of *Tmem97* results in the delayed resolution of inflammatory pain-like response in male but not in female mice

We then performed pain-like behavioral assays similar to those used for the global *Tmem97*^-/-^ mice characterization. We assessed mechanical (*von* Frey), heat (Hargreaves), and cold (acetone) sensitivity in Nav1.8^Cre/+^::*Tmem97*^flx/flx^ mice versus controls. Baseline mechanical thresholds showed no genotype differences in males (**Figure 6A**) or females (**Figure 6B**). Post-CFA, both sexes exhibited significant time × genotype interactions (males: *F_(10,160)_=8.759; ****p<0.0001*; female: *F_(10,180)_=3.721; ****p<0.0001*) and time-dependent hypersensitivity (males: *F_(2.770,44.32)_=150.1; ****p<0.0001*; females: *F_(2.739,49.31)_=172.9; ****p<0.0001*). The effect of CFA was observed as early as 2 hours after the injection in both male (*\*\*\*p=0.0009*) and female mice (*\*\*\*\*p<0.0001*).

**Figure 6.**
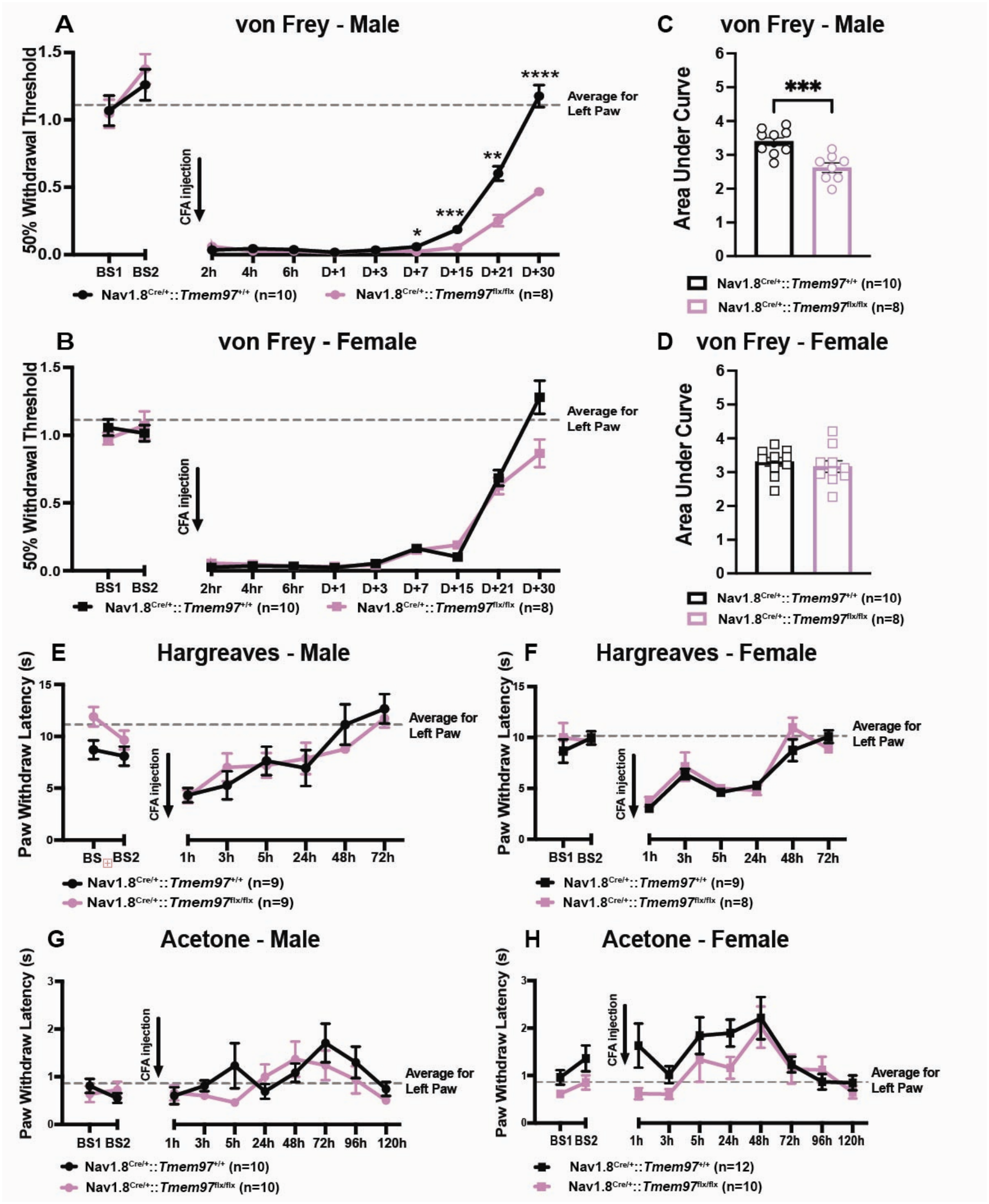
Mechanical, thermal, and cold sensitivity behaviors in Nav1.8^Cre/+^::*Tmem97*^+/+^ and Nav1.8^Cre/+^::*Tmem97*^flx/flx^ mice in both sexes. Nociceptor specific *Tmem97* deletion is associated with mechanical hypersensitivity in CFA-induced inflammatory pain model in (A) males but not in **(B)** females. The effect size for both genotypes was calculated as area under curve (AUC) for **(C)** males and **(D)** females. No significant differences were observed between genotypes in **(E, F)** heat sensitivity or **(G, H)** cold sensitivity. [(A, B, E-H) Two-way ANOVA with Šídák’s multiple comparisons test; **(C, D)** unpaired t-test]. Values are mean ± SEM. *p < 0.05, **p < 0.01, ***p < 0.001, ****p < 0.0001.

Unlike the global loss of *Tmem97*, we observed different effects in males and females with conditional deletion in nociceptors. Male Nav1.8^Cre/+^::*Tmem97*^flx/flx^ mice displayed persistent mechanical hypersensitivity at 30 days post-CFA (****p < 0.0001; **Figure 6A**), contrasting with full recovery in the control males. Delayed resolution of mechanical hypersensitivity was seen in males but not in females (**Figure 6B**). This sex-specific delayed resolution (male: *F_(1,16)_=24.33, *p = 0.0001*; females NS) mirrors global KO trends but with nociceptor-restricted modulation. When we calculated effect size as area under the curve, a genotype effect was observed in males (**Figure 6C**) but not females (**Figure 6D**).

The hypersensitivity associated with nociceptor specific *Tmem97* loss in male mice was specific to mechanical stimuli, consistent with observations in the global *Tmem97*^-/-^ mice. Both Nav1.8^Cre/+^::*Tmem97*^flx/flx^ and control mice showed no main effect of genotype in either sex for hypersensitivity and resolution in response to heat or cold, as assessed by the Hargreaves (**Figure 6E, 6F**) and acetone drop assays (**Figure 6G, 6H**). For the Hargreaves assay, there was a significant main effect of time in males (*F_(7,70)_=4.744; *p=0.0002*) and females (*F_(7,105)_=23.27; p<0.0001*), but no interaction effect or main effect of genotype. Similarly, for the acetone drop test, a significant main effect of time was observed in males (*F_(9,162)_=3.561; *p=0.0005*) and females (*F_(9,180)_=4.855; p<0.0001*), with neither an interaction effect nor a main effect of genotype in either sex.

We assessed local inflammation following intraplantar CFA injection to see whether inflammation persisted longer than usual due to nociceptor-specific *Tmem97* loss by measuring paw temperature with FLIR. Representative images showed that baseline paw temperature averaged around 24 °C (mean ± 2 °C), peaked at 33 °C (mean ± 2 °C), and returned to baseline within a week, with no further changes up to 30 days (**Supplemental Figure 3A**). When effect size was calculated as area under the curve, there was no significant difference between genotypes in either males (**Supplemental Figure 3B**) or females (**Supplemental Figure 3C**). Similar to the global *Tmem97* KO, peripheral sensitization persisted even after inflammation resolved, suggesting that the hypersensitivity observed with nociceptor-specific *Tmem97* loss is primarily driven by neuronal mechanisms rather than prolonged inflammation.

### Transcriptomic analysis reveals that *Tmem97* deletion in nociceptors drives gene expression changes associated with neuronal adaptations underlying persistent inflammatory pain

To investigate CFA-induced molecular changes in mouse DRG between Nav1.8^Cre/+^::*Tmem97*^flx/flx^ conditional knockout and control mice, we performed bulk-RNA sequencing on DRG from each line at baseline or 30 days after CFA. The 30 day post-CFA timepoint was chosen to capture differential gene expression underlying chronic behavioral differences. We performed the differential analysis for four comparisons: 1) WT at baseline (WT.No) vs CKO at baseline (CKO.No) (Nav1.8^Cre/+^::*Tmem97*^+/+^ versus Nav1.8^Cre/+^::*Tmem97*^flx/flx^ before CFA injection) 2) WT 30 days after CFA (WT.CFA) vs CKO 30 days after CFA (CKO.CFA) Nav1.8^Cre/+^::*Tmem97*^+/+^ versus Nav1.8^Cre/+^::*Tmem97*^flx/flx^ 30 days after CFA injection) 3) WT.No vs WT.CFA (Nav1.8^Cre/+^::*Tmem97*^+/+^ before CFA injection vs 30 days after CFA injection) and 4) CKO.No vs CKO.CFA (Nav1.8^Cre/+^::*Tmem97*^flx/flx^ before CFA injection vs 30 days after CFA injection).

Principal component analysis separated samples along PC1 and PC2 within each sex (**Figure 7A, 7B**), with genotype- and treatment-associated differences apparent in both. The quality control analysis is summarized in **Supplemental Figure 4** and quality score with contamination rate is summarized in **Supplemental Table 1**. Venn diagram analysis further illustrated both distinct and overlapping transcriptional changes among the four comparisons (**Figure 7C**). In males, 493 genes were uniquely differentially expressed in the WT.CFA vs WT.No comparison, while only 76 genes were unique to the CKO.CFA vs CKO.No comparison, suggesting that CFA-specific effects in knockout mice result in fewer transcriptional changes at 30 days post-injection compared to the more robust response in wild-type controls. Notably, seven genes (*Gm10800, Gm10801, Gm21738, Capn12, Tmem88, Cyren, Igsf3*) were shared across all four comparisons, indicating a conserved regulatory role. There were 453 genes unique to the WT.CFA vs CKO.CFA comparison, reflecting *Tmem97*-dependent transcriptional changes under inflammatory pain conditions. Additionally, 66 genes unique to the WT.No vs CKO.No comparison were related to calcium signaling (*Rhoq, Capn2, Kcnrg, Stx1b*) and ER stress (*Retsat, Depp1, Hk1*).

**Figure 7.**
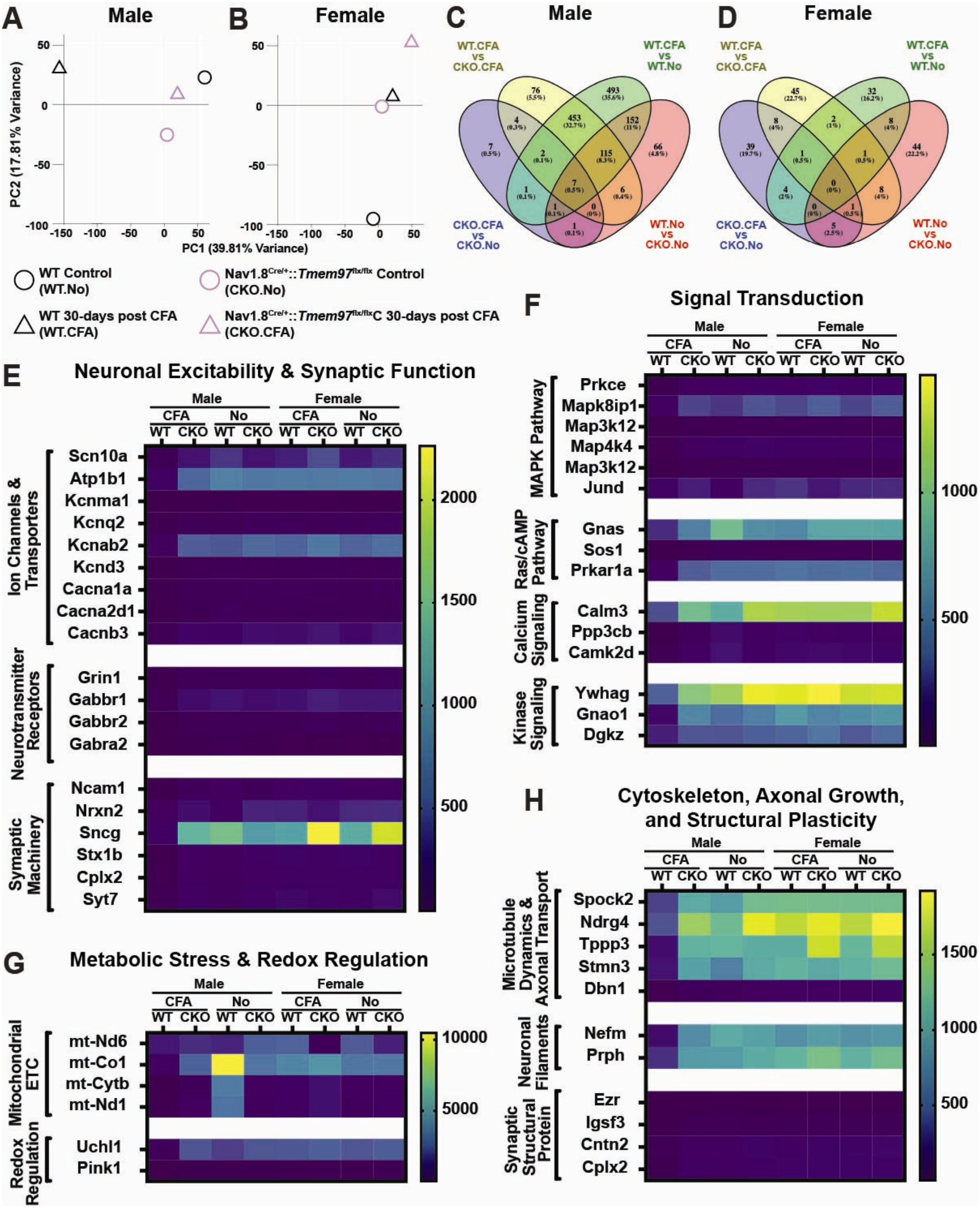
Transcriptomic profiling of DRGs reveals chronic inflammation-driven gene expression changes in Nav1.8^Cre/+^::*Tmem97*^flx/flx^ and control mice. PCA of bulk RNA-seq data from lumbar DRGs showing the distribution of samples by treatment (CFA, 30 days post-injection vs. No CFA) and genotype in **(A)** males and **(B)** females. Each point represents one pooled library. Each point represents one pooled library. Venn diagrams illustrate the overlap of DEGs among four pairwise comparisons for **(C)** male and **(D)** female groups with different genotype and treatment. **(E-H)** Heatmaps display normalized expression levels of selected genes grouped by functional categories across experimental groups. Data represent n = 8-10 mice per group with 2 DRGs from each mice pooled together. WT.CFA (Nav1.8^Cre/+^::*Tmem97*^+/+^, 30-days post CFA injection); CKO.CFA (Nav1.8^Cre/+^::*Tmem97*^flx/flx^, 30-days post CFA injection); WT.No (Nav1.8^Cre/+^::*Tmem97*^+/+^, no CFA injection); CKO.No (Nav1.8^Cre/+^::*Tmem97*^flx/flx^, no CFA injection).

In contrast, females exhibited fewer differentially expressed genes and less overlap among groups (**Figure 7D**). Their transcriptional response to CFA and genetic perturbations was more selective and tightly regulated, with only 45 genes unique to the WT.CFA vs CKO.CFA comparison. Among these, several genes overlapped functionally with those identified in males, including genes involved in mitochondrial energy metabolism (*mt-Nd5, Coq8a*) and calcium signaling (*Atp1a2, Camk2a, Prkg1*). Only 32 genes were uniquely identified in the WT.CFA vs WT.No comparison for females, compared to 493 in males, highlighting clear sex-specific regulatory mechanisms in response to inflammation. No gene was found to intersect all four comparisons for females. Overall, inflammatory and *Tmem97*-associated genetic perturbations led to broader changes in gene expression in male DRG tissue, which may underlie the more pronounced behavioral phenotype observed in conditional knockout males.

Expression heatmaps of DRG gene expression changes across key functional categories revealed differences in normalized expression from the four comparison groups. The observed pattern showed a decrease in gene expression in cKO DRG under baseline conditions, but no significant change 30 days after CFA injection. In wild-type mice, a decrease in gene expression 30 days after CFA injection compared to baseline was observed, whereas in the conditional *Tmem97* knockout, gene expression increased in the DRG at the same timepoint. Genes involved in neuronal excitability and synaptic function, such as *Scn10a, Kcnma1, Kcnq2*, and the synaptic machinery gene *Sncg*, demonstrated altered expression at the transcript level, consistent with enhanced neuronal excitability and synaptic plasticity in the nociceptor-specific knockout DRGs (**Figure 7E**). Changes in signal transduction genes within the MAPK, Ras/cAMP, and calcium signaling pathways (*Mapk8ip1, Gnas, Calm3, Prkce*) indicated broad activation of intracellular signaling cascades (**Figure 7F**). Mitochondrial genes (*mt-Nd6, mt-Co1, mt-Cytb, mt-Nd1*) and metabolic stress markers (*Uchl1*) were downregulated 30 days after CFA injection in control mice, but no change was observed in the knockout before or after CFA injection (**Figure 7G**). Genes associated with cytoskeletal and axonal growth regulation (*Spock2, Ndrg4, Tppp3, Stmn3, Prph, Nefm*) showed more pronounced changes, reflecting heightened structural adaptation (**Figure 7H**). Collectively, these data illustrate that *Tmem97* deletion in nociceptors leads to transcriptional changes that enhance excitability, activate stress and signaling pathways, and drive cytoskeletal and metabolic adaptations, providing a molecular basis for persistent pain hypersensitivity.

### Predicted metabolic and synaptic pathway changes following *Tmem97* deletion in nociceptors

We then performed gene set enrichment analysis (GSEA) to characterize functional properties of *Tmem97*-dependent differentially expressed genes (DEGs) identified in male DRG 30 days post-CFA injection (WT.CFA vs CKO.CFA). Enrichment of Gene Ontology (GO) terms for “biological processes” (BP) and “molecular functions” (MF) revealed candidate transcriptomic changes linked to *Tmem97* deletion (**Figures 8A, 8B**).

**Figure 8.**
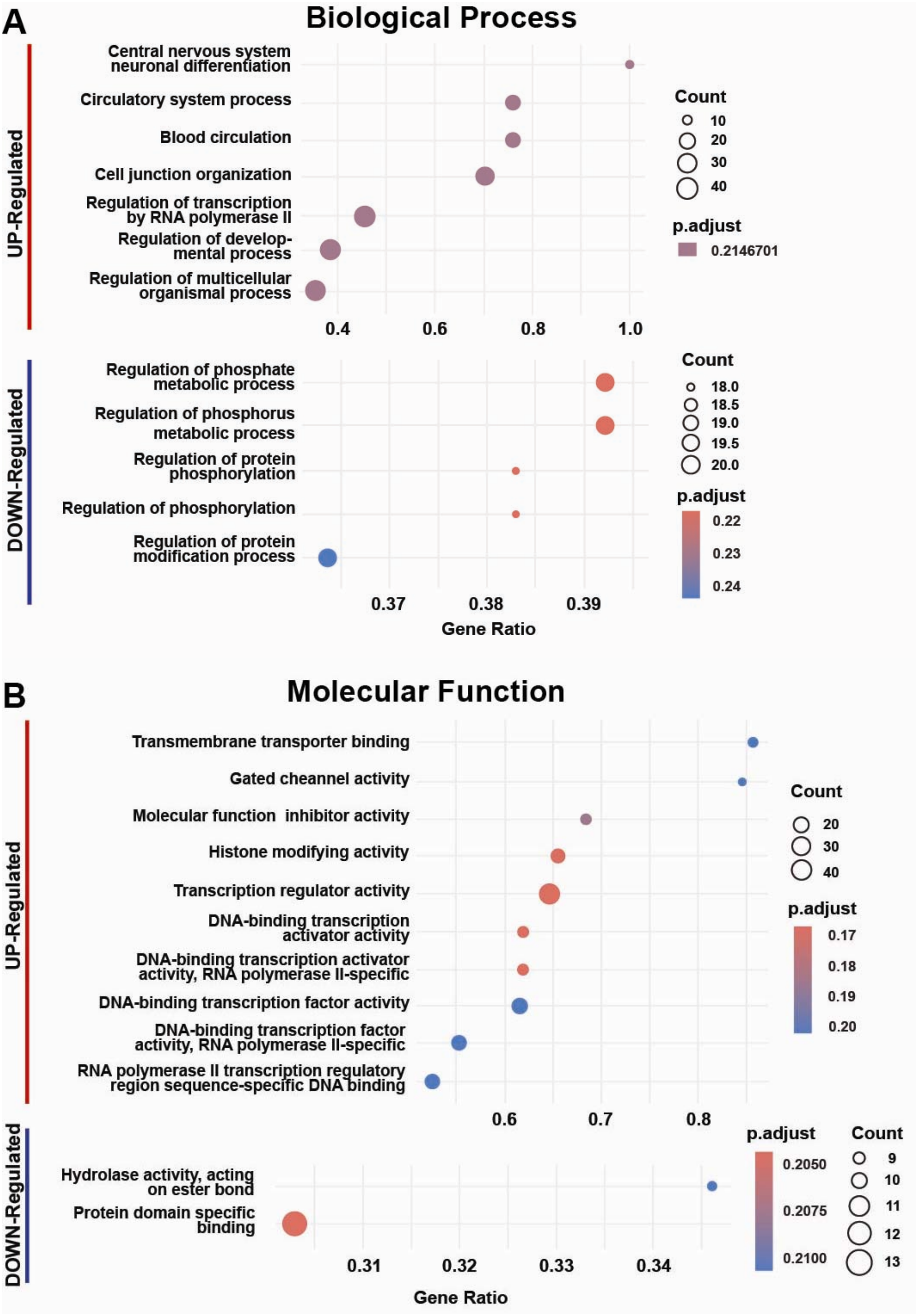
GO enrichment of DEGs in DRG after chronic inflammation. **(A)** Biological process (BP) analysis shows upregulated genes are enriched in neuronal differentiation, circulatory system function, and transcription regulation, while downregulated genes are associated with phosphate metabolism and protein phosphorylation. **(B)** Molecular function (MF) analysis reveals upregulated genes are enriched for transmembrane transporter binding, gated channel activity, and transcription regulation, whereas downregulated genes are linked to hydrolase activity and protein domain-specific binding. Dot size indicates the number of genes per category, and color reflects the p-value for enrichment. Gene ratio represents the proportion of differentially expressed genes associated with each term.

BP analysis highlighted broad metabolic dysfunction in nociceptor-specific *Tmem97* knockouts, with downregulation of tRNA aminoacylation, lipid metabolic processes, and protein phosphorylation regulation (**Figure 8A**). Conversely, upregulated pathways included cell junction assembly, circulatory system regulation, and transcriptional control, suggesting compensatory structural and developmental adaptations. MF analysis revealed reduced catalytic activities (tRNA ligases, hydrolases, kinase regulators) critical for metabolism (**Figure 8B**). Conversely, upregulated MF terms included voltage-gated ion channel activity, transmembrane transporter binding, and histone-modifying enzymes, aligning with heightened excitability and transcriptional regulation.

Collectively, these findings suggest that *Tmem97* deletion in Nav1.8+ neurons may suppress metabolic programs while activating synaptic, ionic, and epigenetic pathways. This transcriptional shift correlates with increased neuronal plasticity and mechanical hypersensitivity, identifying candidate mechanisms for chronic pain persistence.

## Discussion

Although σ2/TMEM97 was only connected to pain processing in rodents only in the last 10 years (43), there has been considerable progress in tying functions of σ2/TMEM97 to molecular, cellular, and system’s level nociceptive processes. σ2/TMEM97 is expressed throughout the body in neuronal and non-neuronal tissue where it has been implicated in a variety of physiological properties. A fundamental question regarding the anatomical location of the pain-modulatory role of σ2/TMEM97 has been largely unanswered with evidence for effects on pain in the central nervous system (25) and the peripheral nervous system (6). The findings presented here (1) support an impact of σ2/TMEM97 in Nav1.8 positive peripheral nociceptors in the context of inflammation-associated pain and (2) identify a series of downstream molecular targets that can be explored in the future to dissect the role of σ2/TMEM97 in pain modulation.

Using global and nociceptor-specific *Tmem97* knockout mice, we show that σ2/TMEM97 is required for normal resolution of inflammation-induced mechanical hypersensitivity, without affecting baseline mechanical thresholds, thermal sensitivity, and the time course of local inflammation. These data show σ2/TMEM97 as a modality- and context-specific regulator of inflammatory pain resolution rather than a general determinant of nociception. In DRG neurons, *Tmem97* loss produces a distinctive calcium phenotype characterized by selectively enhanced ATP-evoked calcium changes and impaired store-operated and ER-dependent calcium signaling, accompanied by transcriptional changes that favor nociceptor hyperexcitability, synaptic plasticity, and metabolic stress. Together, these findings identify σ2/TMEM97 as a potent modulator of calcium homeostasis that shapes how nociceptors adapt to and recover from inflammatory injury.

The selective enhanced ATP-evoked calcium transients in *Tmem97*^*/*^ DRG neurons suggest that σ2/TMEM97 deficiency alters the cellular response to extracellular ATP. This effect may involve purinergic signaling through P2X and/or P2Y (P2X/Y) receptors. ATP released during tissue injury or inflammation can activate P2X receptors and ATP-responsive P2Y subtypes (44, 45). P2X receptors are nonselective channels with Ca^2+^ permeability and can promote afferent depolarization, sensitization and transmitter release at peripheral and central terminals (46, 47). P2X3 is enriched in *Scn10a^+^* nociceptors (48) and P2X3-containing receptors contribute to inflammatory pain-induced sensitization (49). The larger response in *Tmem97*^-/-^ neurons at intermediate, but not lower, ATP concentrations suggests that the effect of σ2/TMEM97 deficiency depends on the concentration of ATP stimulation. ATP also sensitizes inositol trisphosphate receptors (IP Rs), which have substantially lower affinity for ATP than purinergic receptors, raising the possibility that ER calcium release contributes to the response at higher concentrations (50). Given that σ2/TMEM97 can regulate SOCE and membrane cholesterol content in other cell types (13, 31) and that cholesterol-rich membrane domains influence P2X3 localization and function in sensory neurons (51), σ2/TMEM97 could affect ATP-evoked responses through receptor-associated signaling or downstream intracellular calcium handling. However, whether the observed transient calcium increase arises from P2X-mediated influx or P2Y-dependent calcium release, or secondary calcium entry remains to be determined.

We also find that *Tmem97* loss diminishes thapsigargin-evoked SOCE while increasing caffeine-evoked calcium release in DRG neurons. Because the caffeine-induced calcium response reflects ER calcium content, the larger response in *Tmem97*^/^ neurons indicates that ER stores are not depleted, and that σ2/TMEM97 instead supports SOCE itself. This is consistent with evidence that TMEM97 facilitates SOCE activation by limiting cholesterol association with Orai1 (31).

SOCE and ER calcium homeostasis influence ISR activation in sensory neurons (37, 52), which in turn is known to regulate translational control and stress-adaptive gene expression in mammalian cells (53-55). Recent work has shown that σ2/TMEM97 ligands alleviate neuropathic pain-like effects by inhibiting ISR, reducing p-eIF2α and ER stress markers in mouse and human DRG neurons (6). Our data suggest a complementary mechanism at the level of endogenous σ2/TMEM97. In the absence of σ2/TMEM97, exaggerated ATP-evoked calcium influx and impaired store-operated entry may together promote persistent ER stress, driving transcriptional changes that enhance nociceptor excitability and reduce metabolic resilience. In this model, σ2/TMEM97 acts at the intersection of ATP-gated calcium entry and ER calcium homeostasis to tune the threshold and duration of cellular stress during inflammatory pain.

Transcriptomic analyses further reveal that *Tmem97* deficiency leads to downregulation of genes involved in mitochondrial function and metabolic homeostasis, such as *mt-Nd1, mt-Co1,* and *Uchl1*, suggesting mitochondrial dysfunction and a shift toward a senescence-like state in sensory neurons. These changes are likely to compromise cellular energy production and resilience, making nociceptors more susceptible to stress and hyperexcitability.

Additionally, the loss of *Tmem97* is associated with upregulation of genes related to structural plasticity, including cytoskeletal regulators and synaptic machinery, as well as increased expression of epigenetic modifiers and transcriptional coactivators. These alterations point to a rapid reorganization of the neuronal transcriptome, which could facilitate both acute and persistent changes in nociceptor sensitivity. The observed increase in pathways associated with voltage-gated ion channel activity and synaptic gene expression further supports a model in which *Tmem97* loss promotes heightened neuronal excitability and synaptic transmission, thereby amplifying pain signaling during the resolution phase following inflammation. These findings position σ2/TMEM97 as a multimodal regulator of nociceptor function, likely operating through both rapid ion channel modulation and slower transcriptional adaptations.

Among the signal transduction genes showing altered expression in male Nav1.8^Cre/+^::*Tmem97*^flx/flx^ DRG was *Prkce*, encoding PKCε, a kinase with an established role in nociceptor plasticity. PKCε-null mice show normal baseline nociceptive thresholds but markedly attenuated inflammatory hyperalgesia (56), and PKCε activity in peripheral neurons underlies a primed state in which subsequent inflammatory mediators evoke markedly prolonged hypersensitivity for weeks after an acute inflammatory response has resolved (57). This dissociation between acute nociception and a persistent primed state closely parallels the phenotype observed with the loss of *Tmem97* in our chronic inflammatory model. Notably, PKCε-dependent hyperalgesic priming is also sexually dimorphic, occurring in male but not female rodents in an estrogen-dependent manner, whereas activation of ryanodine receptors downstream of PKCε induces priming in both sexes (58). Given that our nociceptor-specific behavioral phenotype was restricted to males (**Figure 6**), and that *Tmem97* loss alters caffeine-evoked, ryanodine receptor-mediated calcium release in DRG neurons (**Figure 4E**), PKCε-dependent priming may serve as a plausible point of convergence between σ2/TMEM97, nociceptor calcium regulation, and the sex-specific failure of inflammatory pain resolution. However, our *in vitro* calcium imaging experiments and transcriptomic measurements were made in different genetic lines – global vs nociceptor-specific loss of *Tmem97,* respectively. Future studies would require determining whether caffeine-evoked, ryanodine receptor-mediated calcium release is similarly altered in DRG neurons from the nociceptor-specific *Tmem97* loss line. An alternative possibility is that the male-specific phenotype reflects less efficient Cre-mediated recombination in female mice rather than a difference in σ2/TMEM97 function.

Based on our finding that nociceptor-specific *Tmem97* deletion alters inflammatory pain-like response, we identify peripheral sensory neurons as an important site of σ2/TMEM97 action for pain modulation. These data suggest that peripheral targeting with modulators of σ2/TMEM97 should be a priority in pharmacological development. Consistent with the feasibility of targeting this neuronal population, the newer generation of σ2/TMEM97 selective modulators such as FEM-1689 acts on mouse and human sensory neurons and alleviate neuropathic pain in σ2/TMEM97-dependent manner (6). These findings raise the possibility that peripherally restricted σ2/TMEM97 modulators could provide analgesia while limiting potential central nervous system effects. This distinction is an important consideration because σ2/TMEM97 has been implicated in synaptic processes relevant to Alzheimer’s disease, and the receptor targeting compounds have affected cognitive performance in mouse models (20, 22, 59). Indeed, in a separate study, we demonstrated global *Tmem97* knockout mice show reduced depression-like behavior after prolonged neuropathic injury compared to WT mice (25). So, σ2/TMEM97 appears to be protective against secondary affective comorbidities after neuropathic pain. However, because deletion was global, those findings cannot be attributed specifically to a central site of action. These studies collectively support the importance of defining the tissue- and context-dependent effects of σ2/TMEM97 modulation as therapeutic strategies and underscores the value of knowing that σ2/TMEM97 in nociceptors can be used to target persistent inflammatory pain.

Our findings also highlight several directions for future work. Because the transcriptomic analysis was designed as an exploratory investigation using pooled DRG sampled at a single timepoint, it was intended to identify candidate molecular pathways rather than to define individual gene-level changes. Future studies with higher cellular and temporal resolution - including cell-type-specific or single-nucleus sequencing across the inflammatory and resolution phases - will be helpful to determine which of these pathways work within nociceptors themselves and how they change over time.

Also, whether the enhanced ATP-evoked response reflects P2X3 activation remains to be determined. Using selective P2X2/3 antagonist in *in vitro* calcium imaging would establish whether the enhanced ATP-evoked response in *Tmem97*^/^ neurons is P2X3-dependent. Moreover, purinergic receptor subtypes differ in their affinity for ATP, and extracellular ATP is rapidly broken down to ADP, AMP and adenosine, which act on their own receptors. The concentrations-dependent responses that our studies have observed with the loss of *Tmem97* may therefore result from recruiting a different balance of excitatory and inhibitory purinergic signaling. More detailed characterization of nociceptor calcium modulation, including pharmacological manipulation of ryanodine receptor signaling, would address the contribution of ER calcium stores. Together, these approaches will be required to establish the molecular events associated with σ2/TMEM97 loss and the failure of inflammatory pain resolution.

Overall, our results support a peripheral, nociceptor-specific role for σ2/TMEM97 in the resolution of inflammatory pain. Mice with global loss of *Tmem97* showed normal mechanical sensitivity before injury and resolved paw inflammation on a normal time course, however their mechanical hypersensitivity persisted longer. Deleting *Tmem97* specific to Nav1.8^+^ nociceptors reproduced this phenotype in males but not in females. At the cellular level, *Tmem97* loss in neurons led to a dysregulated calcium response with larger calcium responses to ATP, reduced store-operated calcium entry, and altered ER calcium release. Taken together, these findings suggest that σ2/TMEM97 normally helps nociceptors return to a normal state once inflammation has subsided, and that in its absence they remain sensitized after the injury itself has healed. Because this role is peripheral, σ2/TMEM97 modulators that do not cross into the central nervous system may be able to relieve persistent inflammatory pain while avoiding central effects.

## Materials and methods

### Animal care and use

All mice were bred and maintained in the animal facilities of the University of Texas at Dallas, except during the generation of transgenic mice. Mice were group-housed in cages with dried corncob bedding and provided food and water a*d libitum*. Animal rooms were maintained at a temperature of 21–23 °C with a 12-hour light/dark cycle: white lights turned on at 6 AM and red lights at 6 PM. Breeding pairs were replaced with new pairs every six generations or fewer to maintain colony health. All animals were genotyped using ear-clipped tissue prior to experimentation, and experiments began when animals were at least 7–8 weeks old. All animal procedures were approved in accordance with the National Institutes of Health guidelines by the Institutional Animal Care and Use Committee at the University of Texas at Dallas (protocol #20-04 and #2023-0092).

For all experiments, we aimed to use equal numbers of males and females from each generation of litters to control for age and sex. Mice used in experiments were either littermates or, when necessary, “cage mates”, defined as mice born from the same male but different females of varying genotypes, raised together in the same cage until weaning. Experimenters were blinded to genotype or treatment during data collection and analysis.

The transgenic mouse lines used in this study included global *Tmem97* knock-out (*Tmem97*^-/-^); Nav1.8 Cre knock-in (Nav1.8^Cre^); (Cre-dependent *Tmem97* loxP-flanked (*Tmem97*^flx/flx^); Cre-dependent GCaMP6f ROSA26 knock-in mice; and Nestin Cre (Nestin^Cre^) mice. For behavioral studies, wild-type (WT) mice were compared to *Tmem97*^-/-^ mice to assess the effects of *Tmem97* deletion. To investigate the nociceptor-specific role of *Tmem97*, we generated a conditional knockout (*Tmem97* cKO) by breeding Nav1.8Cre (nociceptor-specific Cre line) with *Tmem97*^flx/flx^ mice, producing Nav1.8^Cre/+^::*Tmem97*^flx/flx^ (nociceptor-specific *Tmem97* deletion) and Nav1.8^Cre/+^::*Tmem97*^+/+^ (“cage mate” controls lacking LoxP site for *Tmem97* but retaining Cre for one *Scn10a* allele). For *in vitro* DRG calcium imaging, the Nestin-Cre line was crossed with the GCaMP6f line to generate neural cell calcium reporter mice (Nestin-GCaMP6f), which were then crossed with either WT or *Tmem97*^-/-^ mice to compare calcium dynamics in DRG neurons either present or lacking *Tmem97* expression. Other experiments included WT, *Tmem97*^-/-^, Nav1.8^Cre/+^::*Tmem97*^flx/flx^, and Nav1.8^Cre/+^::*Tmem97*^+/+^ mice. Details of each transgenic line are provided below.

### Global *Tmem97* knock-out (*Tmem97*^-/-^) mice

Global *Tmem97* knockout (*Tmem97*^-/-^) mice were kindly donated by D.J.L (University of Miami, Florida). The generation of the *Tmem97*^-/-^ mouse line was previously described (24) and are available through the Mutant Mouse Resource & Research Centers (*Tmem97*^tm1(KOMP)Vlcg^, stock #050147-UCD). For experimental use, *Tmem97*^-/-^ mice were backcrossed in-house to WT C57BL6/J mice > 10 generations (stock #000664, Jackson Laboratory) to produce age-, sex-, and littermate-controlled cohorts.

### Nav1.8 Cre knock-in (Nav1.8^Cre^) mice

Nav1.8 Cre knock-in (Nav1.8-Cre) mice were obtained from T.J.P (University of Texas at Dallas, Texas). This transgenic line expresses Cre recombinase under the control of *Scn10a* (Nav1.8) promoter and was originally generated by Stirling et al. (42) to enable nociceptor-specific gene deletion by crossing with floxed alleles of genes of interest. These animals have been backcrossed >10 generations to C57BL/6J.

### Cre-dependent *Tmem97* LoxP-flanked (*Tmem97*^flx/flx^) mice

Our Cre-dependent *Tmem97* loxP-flanked (*Tmem97* ^flx/flx^) mice on a D2B6F2 background was generated at the Mouse Genome Engineering Transgenic Facility (University of Texas Health Science Center at San Antonio, Texas). These conditional alleles (floxed *Tmem97* allele) were generated by using CRISPR/Cas9 based genetic modification to insert LoxP sites into the *Tmem97* allele (NCBI Reference Sequence: NM_133706.2). As depicted (**Supplemental Figure 2**), we **(1)** identified suitable LoxP insertion sites flanking critical exon 2 and **(2)** designed gRNA (5’crRNA: 5’ TAGGATGGTCATCGGCATTA 3’ and 3’crRNA: 5’ CCGTAACACTGCATGCGCAC 3’) with high specificity score and low off-target mismatches using the CRISPOR website (http://crispor.tefor.net/). **(3)** Next, 5’ and 3’ LoxP donor DNAs were sequentially knocked in at 1 cell and 2 cell embryonic stage following electroporation parameters previously described (60). **(4)** Embryos were incubated for 2 hours post 2^nd^ electroporation and unfused 2 cell embryos were transferred to CD1 background recipient female. A heterozygous female founder was identified by PCR (and Sanger sequencing) and crossed with C57BL/6N male mouse to propagate the established line and dilute further DBA2 background. Two pairs of male and female *Tmem97* floxed heterozygote (*Tmem97* ^flx/+^) were shipped and crossed with WT C57BL6/J mice (Jax000664, Jackson Laboratory) to establish the line at the University of Texas at Dallas. The genotype was confirmed by PCR using primers (fwd-5’ CCATTGGGTAGTGTTAAGCTGGAGC 3’ and rvs-5’ CACATATCTGCTGCCAGAACAGCCTAG 3’) for 5’ LoxP site and (fwd-5’ GAAGAAAGACCAAGCCACTTGCAAATGG 3’ and rvs-5’ CAGGTATCGGGTTGAATATGAAGCTTTGTG 3’) for 3’ LoxP site. The band size is 299bp (floxed) / 265bp (WT) for 5’ LoxP site and 412bp (floxed) / 378bp (WT) for 3’ LoxP site. The protocol of the PCR cycle includes 30 cycles of denaturing for 10 seconds at 98°C, annealing for 5 seconds at 60°C and extension for 5 seconds at 68°C. The example of genotyped gel image and founder mice sequencing at 3’ and 5’ LoxP sites are provided (**Supplemental Figure 2**). **(5)** Subsequently, *Tmem97* floxed mice were then bred with Cre-dependent Nav1.8 mice in C57BL6 background to produce mixed strain mice that have nociceptor specific deletion of *Tmem97* and overall mixed background strain (DBA/C57BL/6 x C57BL/6J). Control mice used had normal *Tmem97^+/+^*allele along with the Cre allele to control for non-specific Cre effects in the same background mix as experimental mice.

### Cre-dependent GCaMP6f ^(ROSA26)^ knock-in (GCaMP6f) mice

The Cre-inducible GCaMP6f knock-in mice (*Gt(ROSA)26Sor^tm95.1(CAG-GCaMP6f)Hze^*); stock #028865, Jackson Laboratory) were purchased from the Jackson Laboratory (Bar Harbor, ME). This transgenic line harbors a floxed-STOP cassette upstream of the GCaMP6f, a genetically encoded calcium indicator (GECI), inserted at the ROSA26 locus. Cre recombinase-mediated excision of the STOP cassette enables GCaMP6f in a Cre-dependent manner. Mice heterozygous or homozygous for GCaMP6f allele were used in experiments. These animals have been backcrossed >10 generations to C57BL/6J.

### Nestin Cre (Nestin^Cre^) mice

Nestin Cre (Nestin^Cre^) mice (B6.Cg-Tg (Nes-cre)1Kln/J; stock #003771, Jackson Laboratory; mixed C57BL/6/SJL background) were purchased from the Jackson Laboratory (Bar Harbor, ME). Upon arrival, Nestin^Cre^ mice were backcrossed for over 10 generations with WT C57BL6/J mice (stock #Jax000664, Jackson Laboratory) to establish a congenic line. This transgenic line expresses Cre recombinase under the control of the *Nestin* promoter, targeting neural progenitor cells. Mice positive for the Nestin-Cre transgene were utilized in subsequent breeding and experiments. These animals have been backcrossed >10 generations to C57BL/6J.

### Inflammatory pain model

#### Induction of peripheral inflammation

Complete Freund’s Adjuvant (CFA; InvivoGen, cat.# vac-cfa-10) was used to induce inflammation. Before injection, CFA was warmed in a 40 °C water bath within an incubator and thoroughly vortexed prior to volume aspiration. 1 mg/ml concentration (10 µl) was administered via insulin syringe into the plantar region of the right paw. Mice were temporarily restrained in ventilated 50 ml conical tubes during intraplantar injections.

### Behavioral and inflammation testing Experimental overview

Three different behavioral assays were used to measure mechanical and thermal sensitivity: *von* Frey, Hargreaves, and the acetone drop test. Mechanical sensitivity using *von* Frey was recorded on two days prior to CFA injection and at the following time points after injection: 2-, 4- and 6-hours, as well as 1-, 3-, 7-, 15-, 21- and 30-days post-CFA. Thermal sensitivity using the Hargreaves assay was measured on two days before CFA injection and at 1-, 3- and 5-hours, and 1-, 2- and 3-days post-injection. Cold sensitivity using the acetone drop test was assessed on two days before CFA injection and at 1-, 3-, and 5-hours, and 1-, 2-, 3-, 4- and 5-days following CFA injection. Inflammation assessments were performed on the same cohort of mice that underwent mechanical sensitivity testing. Color thermograms using the FLIR camera were taken on two days of baseline before CFA injection and at 2-, 4-, and 6-hours, and 1-, 2-, 3-, 4-, 5-, 6- and 7-days post-injection.

All experiments were conducted with multiple cohorts over time. Each behavioral assay was performed on a separate cohort of mice, except for the mechanical sensitivity cohort, in which inflammation signs were also assessed. Each cohort included either a mix of WT and *Tmem97*^-/-^ mice or a mix of Nav1.8^Cre/+^::*Tmem97*^flx/flx^ and Nav1.8^Cre/+^::*Tmem97*^+/+^ mice of both sexes. Behavioral testing for male and female mice was conducted on different days, at different times of day, or in different rooms, to keep the sexes separate. Experimenters were blinded to genotype for all behavioral assays, and each assay was conducted and analyzed by a mix of two or three experimenters as follows: von Frey (TE, VMH, and ZSH), Hargreaves (ADR, VMH, and ZSH), acetone drop test (ADR and ZSH), and inflammation assessment (TE, ZSH, and BAJ).

### Mechanical sensitivity test using vonFrey

Mice were placed in a 10 × 10 × 15 cm Plexiglass enclosure covered with black opaque plastic dividers, on a wired mesh, and habituated to 60–70 dB white noise for approximately two hours, with the experimenter present during the last 30 minutes before testing. Mechanical sensitivity was assessed by measuring withdrawal thresholds on both hind paws using calibrated von Frey filaments ranging from 0.02 to 2.56 g (0.2–25.6 mN). During testing, the filament was applied to the plantar surface of the hind paw, starting with the smallest filament and pressing until it bent to 30 °C for about two seconds. The mechanical threshold for each trial was defined as the filament that elicited a withdrawal response, characterized by paw withdrawal followed by a brief shake, lick, or lift. For each animal, both paws were tested twice per session, with at least 15 minutes between trials, using the up-down method as described in prior studies (61, 62). The measurements from both trials were then averaged to determine the 50% withdrawal threshold.

#### Thermal sensitivity test using Hargreaves

Mice were placed in a 10 × 10 × 15 cm Plexiglass enclosure covered with black cardboard on a heated glass plate (31–32 °C) of the Hargreaves machine (IITC Series 8 Model 390) and habituated to 60–70 dB white noise for approximately one hour, with the experimenter present during the last 30 minutes before testing. Heat sensitivity was assessed using the thermal plantar assay (also known as the Hargreaves assay) (63). After habituation, a radiant heat source (light beam generator) was focused on the plantar hind paw of both the CFA-injected right and un-injected left hind paws. Paw withdrawal latency (PWL) - the time until lifting the paw in response to the noxious heat stimulus - was measured, with a 20-second cutoff to prevent tissue damage. If the PWL exceeded 20 seconds, the measurement was repeated after one hour. Baseline measurements were taken twice consecutively for two days prior to CFA injection, and after the injection. Two trials were conducted for each hind paw, with at least 15 minutes between trials. The measurements from both trials were averaged to determine the average PWL.

#### Thermal sensitivity test using acetone drop test

Mice were placed in a 10 × 10 × 15 cm Plexiglass enclosure covered with black cardboard on a wired mesh and habituated to 60–70 dB white noise for approximately two hours, with the experimenter present during the last 30 minutes before testing. Cold sensitivity was evaluated by drawing acetone (Ward’s Science, cat. #470300-058) into a syringe fitted with a custom-made pipe-shaped dropper, then applying a single drop (∼10 µL) to the plantar surface of the hind paw at a time. At the moment of acetone application, a stopwatch was started to measure paw movement. The time each mouse spent holding the treated paw elevated above the mesh was recorded over a 60-second interval, as a measure of nocifensive response as previously described (64). Baseline measurements were taken twice consecutively for two days prior to CFA injection and after the injection. Two trials were conducted for each hind paw, with at least 15 minutes between trials. The measurements from both trials were averaged to determine the average paw movement.

### Assessment of inflammation

Inflammatory signs were measured through surface temperature changes before and after CFA administration Mice were acclimated in black-covered plexiglass chambers (10 × 10 × 15 cm) with white noise (60-65 dB) for 60-minutes on wire mesh, including 30 minutes with an experimenter present. Paw and whole-body thermograms were acquired using a FLIR T650sc Professional Thermal Camera (Teledyne FLIR LLC) with ±0.04 °C thermal sensitivity at multiple timepoints across inflammation resolution. Temperature data were analyzed using FLIR Thermal Studio Suite Software (Teledyne FLIR LLC). Measurements occurred at multiple timepoints across inflammation resolution and prior to von Frey testing.

### Tissue harvest DRG extraction

Mice were euthanized and lumbar DRG cells innervating the paw were harvested for histological quantification at specified time points. The dissected spinal column with attached rib cage was transferred to ice-cold calcium- and magnesium-free HBSS medium (Gibco, #14170112) containing 10 mM HEPES (Gibco, #15630080). Excess tissue was trimmed to expose spinal vertebrae, and the spinal column was bisected laterally along the dorsal-ventral axis using small, curved scissors, with the rib cage providing structural support. The bisected column containing the exposed spinal cord was then transferred to ice-cold Hibernate-A medium (Gibco, #A1247501).

Under a dissecting microscope (Olympus, SZX12), the spine was carefully removed, and paw-innervating lumbar DRGs were identified by vertebral counting starting at T13 (aligned with the terminal rib). DRGs were extracted using bent forceps and placed in a petri dish filled with ice-cold Hibernate-A medium. Microsurgical scissors were used to trim DRG roots before processing for histological quantification, DRG primary culture for calcium imaging, or bulk RNA sequencing sample preparation. To accommodate strain-specific anatomical differences (65), different lumbar DRGs were collected. For histological quantification, lumbar (L4, L5) DRGs were collected from WT and *Tmem97*^-/-^ mice; and lumbar (L3, L4) DRGs were collected from Nav1.8^Cre/+^::*Tmem97*^flx/flx^ and Nav1.8^Cre/+^::*Tmem97*^+/+^ mice. For calcium imaging, all lumbar DRGs from both sides were used from Nestin^Cre^-GCaMP6f crossed with either WT or *Tmem97*^-/-^ male mice (male, n=2) for constellation pharmacology experiments. For sequencing, lumbar (L3 - L5) DRGs were used from Nav1.8^Cre/+^::*Tmem97*^flx/flx^ and Nav1.8^Cre/+^::*Tmem97*^+/+^ mice and pooled together (n=8-10 for each group).

### Histological quantification

#### DRG sample preparation

For histological quantification, lumbar (L4, L5) DRGs were collected from WT and *Tmem97*^-/-^ mice, while other lumbar (L3, L4) DRGs were collected from Nav1.8^Cre/+^::*Tmem97*^flx/flx^ and Nav1.8^Cre/+^::*Tmem97*^+/+^ mice. The extracted DRGs were transferred to ice-cold 4% paraformaldehyde (PFA) solution in 1X phosphate-buffered saline (PBS, pH 7.4) in a 24-well plate and stored overnight at 4°C. The following day, post-fixed DRGs were transferred to custom-made polystyrene inserts with mesh bottoms, designed to fit into a 24-well plate. The DRGs in the polystyrene insert were washed three times with ice-cold 1X PBS for 30 seconds each and then cryoprotected by sequential immersion in 10%, 20%, and 30% sucrose solutions over three consecutive days. On the fourth day, the DRGs were carefully removed, embedded in OCT compound in a small cryomold, and then frozen over dry ice. The OCT-embedded DRGs were sectioned at 15–20 μm and directly mounted onto Superfrost glass slides (VWR), then air-dried for two hours at -20°C on a cryostat (Leica, CM 1850UV). The DRG sections on slides were then used for in situ hybridization using the RNAscope v2 kit (ACD, #323110), followed by immunohistochemistry (IHC).

#### RNAscope *in situ* hybridization

RNAscope in situ hybridization was performed using the RNAscope fluorescent multiplex assay v2 kit (ACD, #323110), along with the *Tmem97* probe (ACD, #527591), the *Scn10a* probe (ACD, #246011-C3), and the *Fabp7* probe (ACD, #414651-C2). Slides with DRG sections were immersed in ice-cold 10% neutral buffered formalin (NBF) (Sigma, #HT501128) for 15 minutes, then subjected to serial ethanol dehydration in 50%, 70%, and two changes of 100% ethanol for five minutes each. The slides were then air-dried at room temperature. Subsequently, the slides were incubated with hydrogen peroxide for 10 minutes and washed twice with distilled water at room temperature. After this, the slides were dipped in water at 95–97°C for 10 seconds and immediately immersed in 1× Target Retrieval Reagent (#322000, ACD) at 95–97°C inside a steamer (Hamilton Beach) for five minutes. Following target retrieval, the slides were transferred to distilled water for 15 seconds to cool, then placed in 100% ethanol for three minutes, and finally air-dried at room temperature. Once dried, hydrophobic barriers were drawn around each DRG section using an ImmEdge pen (Vector Lab, #H-4000) and left to air dry at room temperature. Protease III was applied to the DRG sections and incubated for 25 minutes at 40°C in a humidity-controlled tray within the HybEZ II oven. After protease treatment, the slides were washed twice for two minutes each with 1× wash buffer (#310091, ACD). The *Tmem97* probe was applied to DRG sections from WT and *Tmem97*^-/-^ mice. For multiplexing, a mixture of *Tmem97*, *Scn10a*, and *Fabp7* probes, prepared at a 1:50 dilution of C2 and C3 probes in the C1 probe, was applied to DRG sections from Nav1.8^Cre/+^::*Tmem97*^flx/flx^ and Nav1.8^Cre/+^::*Tmem97*^+/+^ mice. Slides were incubated with probes for two hours at 40°C in a humidity-controlled tray within the HybEZ II oven.

After probe hybridization, slides underwent a series of AMP hybridization steps using AMP1 for 30 minutes, AMP2 for 30 minutes, and AMP3 for 15 minutes at 40°C, with washes in between each step. Following the final wash, signal detection was achieved by sequential incubation with C1-specific HRP conjugates for the Tmem97 probe for 15 minutes, Opal dye diluted in TSA buffer (ACD, #322809) for 30 minutes, and HRP Blocker for 15 minutes at 40°C. Slides were washed with 1X washing buffer between each step. After the HRP blocking step, slides intended for IHC proceeded immediately to the blocking step without further washing. For slides not subjected to IHC, further development of C2 and C3-specific HRP signals was performed. Opal dye 570 (AKOYA, #OP-001003), Opal dye 520 (AKOYA, #OP-001001), and Opal dye 690 (AKOYA, #OP-001006) were used for the C1, C2, and C3 targets, respectively, in combinations that did not overlap with subsequent IHC. Slides not requiring further IHC were counterstained with DAPI and coverslipped using anti-fade mounting medium (Vectashield, ZK0711). Slides were allowed to harden at room temperature in the dark for at least one hour before imaging.

### Immunohistochemistry (IHC)

After the final blocking step for RNAscope *in situ* hybridization and without an intervening wash, slides were immediately processed for IHC. The slides were incubated in an IHC blocking solution consisting of 10% normal goat serum (Vector, S-1000-20), 1% bovine serum albumin (Sigma Aldrich, #A9576), 0.1% Triton X-100 (Sigma Aldrich, #T8787), and 0.05% Tween-20 (Acros Organics, Cas# 9005-64-5) in 1X PBS for one hour at room temperature. During this blocking step, primary antibodies were prepared in a solution containing 2% normal goat serum, 1% bovine serum albumin, 0.1% Triton X-100, and 0.05% Tween-20 in 1X PBS. The following primary antibodies were used for dual ISH and IHC staining: rabbit anti-βIII-tubulin (Sigma Aldrich, #T8578), mouse anti-neurofilament 200 (NF200, Sigma Aldrich, #N0142) at 1:500, chicken anti-peripherin (Encor, #CPCA-PERI) at 1:1000, rabbit anti-calcitonin gene-related peptide (Sigma Aldrich, #PC205L) at 1:1000, and IB4 conjugated to Alexa Fluor 647 (Fisher Scientific, #I32450) at 1:500. Slides were incubated overnight at 4°C in the primary antibody solution containing the appropriate antibody combinations.

The following day, slides were washed three times for five minutes each in 1X PBS and then incubated with secondary antibody solution for two hours at room temperature. The secondary antibodies used included goat anti-chicken Alexa Fluor 488 (Thermo Fisher Scientific, #A11039), goat anti-mouse Alexa 555 (Fisher Scientific, #A21422), and goat anti-rabbit Alexa 488 (Abcam, #ab150077). Finally, slides were counterstained with DAPI and coverslipped using anti-fade mounting medium (Vectashield, ZK0711). The slides were allowed to harden at room temperature in the dark for at least one hour before imaging.

### Imaging and Analysis

All fluorescent images were acquired within 48 hours post-processing to preserve signal integrity. DRG sections were imaged using an FV4000 confocal laser microscope (Evident Scientific) coupled to an IX83 inverted microscope (Olympus). Full DRG specimens were captured at 40× magnification and the zoomed region was acquired at 40X magnification with 2X zoom. The entire image was reconstructed via mosaic imaging. Representative images were curated using cellSens software (Olympus).

Quantification of cell-type-specific *Tmem97* RNA expression was performed in Imaris software (Oxford Instruments). Neuronal boundaries were defined using the auto-segmentation feature, iteratively trained through manual labeling of cell bodies and background by the experimenter. Further refinements included parameter adjustments and filtering based on fluorescence intensity, neuronal morphology, minimum threshold, diameter, and sphericity. These optimized settings were applied uniformly across the dataset, with validation performed on the initial image to confirm consistency. RNA spot quantification employed the "spot" feature with these parameters: 1) Estimated RNA dot diameter and 2) Quality threshold-adjusted noise filtering via intensity histograms. *Tmem97* RNA counts per neuron were derived through object-object analysis, with cell diameter data concurrently extracted for statistical evaluation.

### Calcium imaging

#### Coverslip preparation

Round German coverslips (Bellco Glass, #1943-00005; 5mm, #1 thickness) underwent sequential pretreatment of overnight soaking in 1M HCl, water rinsing, 2-hour ethanol immersion, and storage in 70% ethanol. One day prior to DRG culture, dried coverslips were placed in 24-well plates and coated with 10–15 µL of 0.05 mg/mL poly-D-lysine hydrobromide (PDL; Sigma, #P77405) overnight at 37°C. Before cell seeding, coated coverslips were washed with sterile water and air-dried under a laminar flow hood.

### Dissociation of DRG neurons

“Complete” Neurobasal A medium was prepared by filtering a mixture containing Neurobasal A (Gibco, #A13710-01), heat-inactivated fetal bovine serum (VWR, #10802-772), B27 supplement (Gibco, #17504-044-50X), penicillin-streptomycin (Fisher, #15070063), and GlutaMax (Gibco, #35050-061). Dissected mouse DRGs were enzymatically dissociated via 45-minute incubation at 37°C in collagenase (2.25 mg/mL; Sigma, #C6885), dispase (1 mg/mL; Gibco, #17105041), and papain (Worthington, #LS003126), with gentle inversion. Post-digestion tissues were washed four times with warm HBSS/HEPES (Gibco, #14170-112/#15630-080), followed by trituration in DNase I-supplemented media (1 mg/mL; Sigma, #11284932001) using progressively smaller needles (18G, 23G, 27G). The suspension was filtered through a 40 µm strainer (Falcon, #352340), centrifuged (1000 rpm, 4 min), and resuspended for plating on PDL-coated coverslips. Cells adhered for 2–3 hours at 37°C/5% CO before media addition for overnight culture.

### *In vitro* calcium imaging

Cellular Ca²⁺ dynamics were assessed in DRG neurons from Nestin-Cre::GCaMP6f and Nestin-Cre::GCaMP6f::*Tmem97*^/^ mice for receptor-operated (ROCE) calcium entry protocols for constellation pharmacology. ROCE solutions included AITC (50, 100, 300 µM), ATP (10, 25, 50 µM), caffeine (5, 10, 20 mM), menthol (50, 100, 250 µM), histamine (10, 50, 100 µM), and KCl (60 mM), prepared from stocks. For ROCE experiments, extracellular recording solution (8.75g of NaCl, 2.38g of HEPES, 1.44g of glucose, 2ml of 2.8M KCl, 1ml of 2M CaCl_2_ and 1ml of 1M MgCl_2_ in 970ml of DI water (pH 7.4, mOsm/L 320 ± 3 units)) was prepared. Store-operated calcium entry (SOCE) measurements employed Ca² -free solution (3.77g NaCl, 0.185g KCl, 0.38g EGTA, 1.5mL 1M MgCl_2_, 2.8g glucose, 1.2g HEPES/500mL H O) with 5 µM thapsigargin (Tocris, #1138) to block SERCA pumps. Extracellular Ca²⁺ was then restored by perfusion with standard recording solution in bath, and SOCE was quantified as the AUC of the Ca²⁺ response following re-addition. For SOCE experiment, primary mouse DRG from WT and *Tmem97*^-/-^ were loaded with 10 µM Fluo-4 AM (Invitrogen, #F14201) and 2.5 µM Pluronic F-127 in Ca²⁺/Mg²⁺-free HBSS/HEPES for 30 minutes, followed by 30-minute dye-free incubation.

Compounds were delivered via nitrogen-pressurized perfusion system using syringes prefilled with 30 mL testing solutions and 50 mL recording solution. Imaging utilized an IX73 inverted microscope (Olympus) with X-Cite Xylis XT720S LED (480nm excitation) and Hamamatsu OrcaFusion camera (1 frame/s acquisition via cellSens Dimension). ROIs were manually drawn around neurons, with fluorescence intensity analyzed using Python scripts to subtract background and calculate ΔF/F (baseline-normalized changes). KCl-nonresponsive cells were excluded, and area-under-curve (AUC) analyses quantified response magnitudes.

### Bulk-RNA sequencing

#### DRG sample preparation

For sequencing, lumbar (L3 - L5) DRGs ipsilateral to the CFA-injected paw were harvested from male and female Nav1.8^Cre/+^::*Tmem97*^flx/flx^ mice and Cre-positive control (Nav1.8^Cre/+^::*Tmem97*^+/+^) mice, comparing untreated groups with cohorts 30 days post-CFA injection (n = pooled 8-10 DRGs /group). DRGs were pooled and processed as a single library per group, with eight samples corresponding to each sex × genotype × treatment combination. DRGs were pooled in pre-chilled Eppendorf tubes, snap-frozen on dry ice, and stored at −80 °C until processing.

### RNA purification

Total RNA was isolated using the MasterPure Complete DNA/RNA Purification Kit (Epicenter) with modifications. Work surfaces and tools were treated with RNase Away (Fisher #2123621) prior to use. DRGs were homogenized in a glass Dounce homogenizer (Wheaton) using loose-tight pestle cycles. Lysis buffer (300 μL/sample) containing Proteinase K was added incrementally during grinding. Homogenates were incubated at 65°C for 15 minutes with vortexing every 5 minutes, then chilled on ice. Nucleic acids were precipitated with MPC reagent, centrifuged (10 minutes, 1000 rcf, 4°C). The supernatant was transferred to a clean tube, mixed with 500 μL of isopropanol (Sigma, #190764) and inverted for 40 times until the small pellet was formed. Pellets underwent DNase I digestion (37°C, 10-30 minutes) followed by repeat precipitation. RNA was washed twice with 70% ethanol, air-dried, and resuspended in 20 μL TE buffer. Quality was assessed via NanoDrop 2000 (Thermo) and Fragment Analyzer 5200 (Agilent) at UT Dallas Genome Center. Samples #2 and #4 required duplicate DNase treatments to meet QA/QC thresholds (**Table S1**).

### Bulk-RNA sequencing

Stranded cDNA libraries were prepared with Illumina kits following manufacturer protocols. Quantified libraries were sequenced on an Illumina NextSeq2000 (100bp single-end reads). All library construction and sequencing workflows were executed at the University of Texas at Dallas Genome Core facilities.

### Analysis

Raw FASTQ files were assessed for quality using FastQC and adapter sequences were trimmed with fastp with a minimum retained read length of 25 bp. Trimmed reads were re-evaluated with FastQC. Single-end reads were aligned to the mouse reference genome (mm10) using HISAT2 (v2.2.1) with a prebuilt mm10 index and GENCODE vM25 annotation. SAM files were sorted and converted to BAM format with samtools (v1.18), alignment quality was assessed with samtools flagstat, and BAM files were indexed for downstream analysis.

Gene- and transcript-level abundance estimates (TPM, FPKM, and coverage) were generated with StringTie (v2.2.1) and expression matrices were assembled across samples with a custom script. Gene-level counts were obtained with htseq-count.

Differential expression analysis was performed in R using NOISeq. Genes with fewer than 5 counts in at least 2 samples were removed, and the analysis was restricted to protein-coding genes as annotated in EnsDb.Mmusculus.v79. Because each group comprised a single pooled library, NOISeq was run in its no-replicate mode (replicates = "no", k = 1) with upper-quartile normalization (norm = "uq"). This parameter simulates technical replicates to estimate noise, and no biological variance could be estimated. Males and females were analyzed separately, with genotype and treatment combined into a single four-level factor. Four pairwise comparisons were made within each sex: WT.No vs CKO.No, WT.CFA vs CKO.CFA, WT.No vs WT.CFA, and CKO.No vs CKO.CFA. Genes were considered differentially expressed at a NOISeq probability of prob > 0.8 together with an absolute log2 fold change greater than log2(1.5). Overlap among comparisons was visualized with Venn diagrams, and principal component analysis was performed on log2-transformed counts.

Functional enrichment was assessed using GAGE and clusterProfiler. Gene set enrichment analysis was performed with gseGO on genes ranked by log2 fold change, and KEGG pathway analysis with enrichKEGG and gseKEGG. Enrichment analyses were run with permissive significance cutoffs (p < 0.5 for GO, p < 0.1 for KEGG) and are therefore reported as exploratory.

### Statistical Analyses

All statistical data analyses were conducted using Prism (GraphPad V10), and data are presented as mean ± SEM unless otherwise noted. For behavioral time-course data (mechanical, thermal, and cold sensitivity assays), a two-way repeated-measures ANOVA (time × genotype) was used, followed by Šídák’s multiple comparisons test to compare genotypes at individual timepoints. Effect size across each time course was calculated as the area under the curve (AUC) for each animal, and AUC values were compared between genotypes using an unpaired two-tailed t-test. For quantification of *Tmem97* expression by *in situ* hybridization across neuronal subtypes and cell-size bins, a one-way ANOVA with Šídák’s multiple comparisons test was applied across groups, or an unpaired two-tailed t-test when only two groups were compared. For calcium imaging experiments, dose-response data and stimulus-evoked responses were analyzed by two-way ANOVA with Šídák’s multiple comparisons test across concentrations and genotypes, while store-operated calcium entry (SOCE) responses were compared between genotypes using an unpaired two-tailed t-test. For all tests, differences were considered statistically significant at p<0.05 (*p<0.05, **p<0.01, ***p<0.001, ****p<0.0001).

## Supporting information

Supplemental Figure 1. Inflammation resolution is unaffected by global Tmem97 deletion.

Supplemental Figure 2. Schematic diagram of generating conditional nociceptor-specific Tmem97 KO mice.

Supplemental Figure 3. Inflammation resolution is unaffected by nociceptor-specific Tmem97 deletion.

Supplemental Figure 4. RNA integrity was assessed using the Fragment Analyzer 5200 (Agilent) at the UT Dallas Genome Center.

## Acknowledgements

We extend our gratitude to members of the Kolber lab for their support throughout this work. We thank Dr. Yeunhee Kim (UTD Genome Center) for genomic sequencing support, Dr. Joe Lombardo (UTD Imaging and Histology Core Facility) for microscopy support, Rochy Shen for IT support and Tomas Silva Santisteban for Imaris image analysis support. We also thank the Lab Animal Resource Center (LARC) staff at UT Dallas for animal husbandry and Dr. Stephanie Shiers for guidance on RNAscope and immunohistochemistry. This research was supported by National Institutes of Health grants F31NS129269, T32NS073548 (VMH), R01DK115478 and R61NS127271 (BJK), UG3NS131304 (SFM, MSY, TJP), and T32NS073548 (JLS); the University of Texas at Dallas McDermott Graduate Fellowship (VMH); and Summer Undergraduate Research Fellowships (SURF) from the American Physiological Society (ZHS, 2024; BAJ, 2025).

## Author Contribution

VMH wrote the manuscript. VMH, MSY, TJP, BJK conceptualized and designed the experiment. VMH, ZHS, BAJ, ADR and TE generated data. VMH, ZHS, BAJ, ADR, NNI and KM analyzed the data. VMH and ZHS created the figures. RP generated the transgenic mice, and DJL provided the transgenic mice. VMH, ZHS, BAJ, ADR, KM, MH, JLS, MSY, SFM, TJP, and BJK aided in manuscript revision. MSY, SFM, TJP and BJK supervised the project and provided feedback on the content and structure of the manuscript. All authors discussed and commented on the manuscript.

## Supplemental Figures and Legends

**Supplemental Figure 1.**
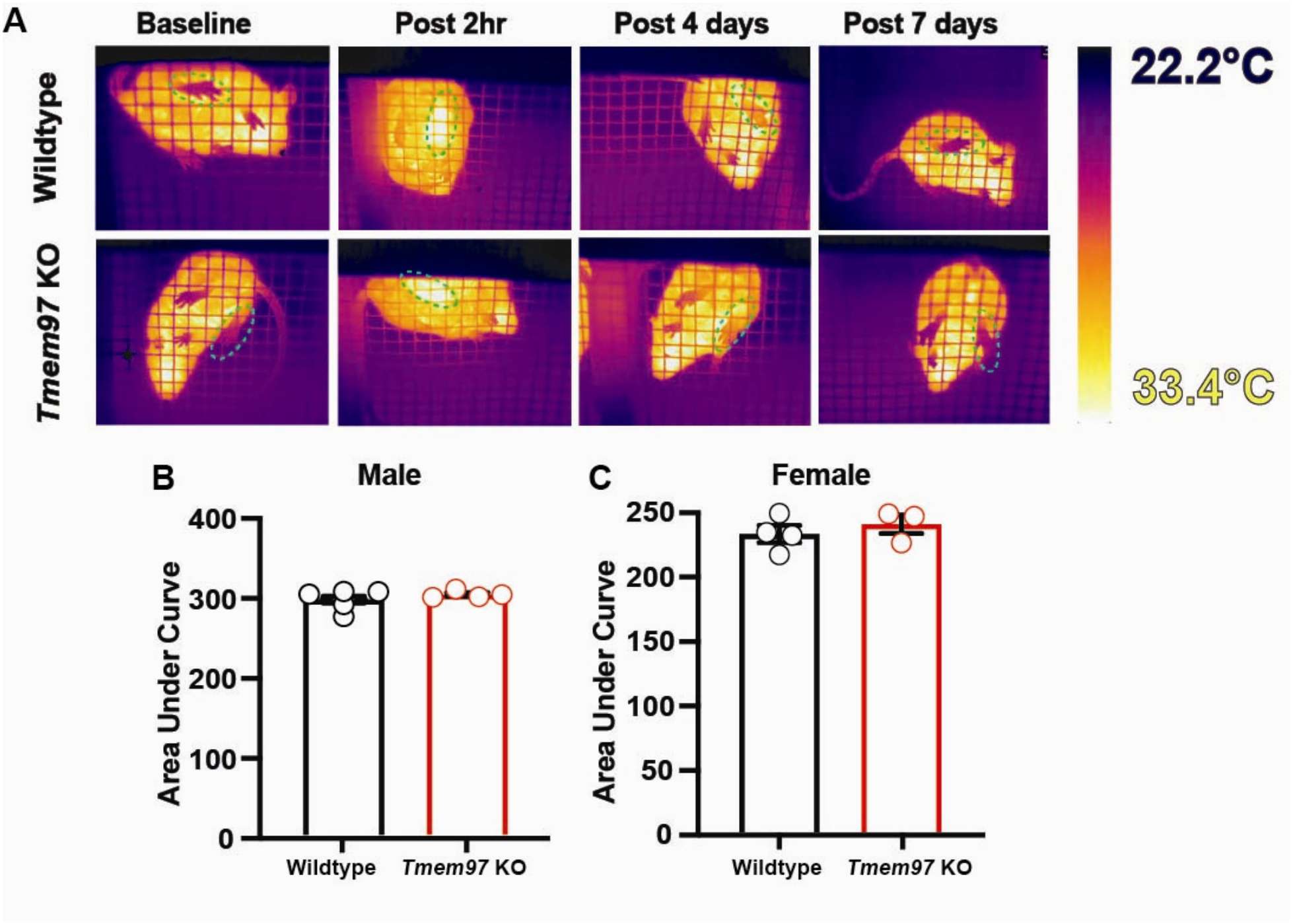
Inflammation resolution is unaffected by global *Tmem97* deletion. **(A)**Thermal imaging of hind paws (green dotted circle) following intraplantar CFA injection shows baseline paw temperature (24°C ± 2°C) and the highest peak at 2 hours after injection and returning to baseline within 7 days, regardless of genotype. The effect size was calculated by area under the curve (AUC) the change in paw temperature over 7 days. No significant genotype difference was observed in **(B)** male and **(C)** female mice. [Unpaired t-test] Values are mean ± SEM.

**Supplemental Figure 2.**
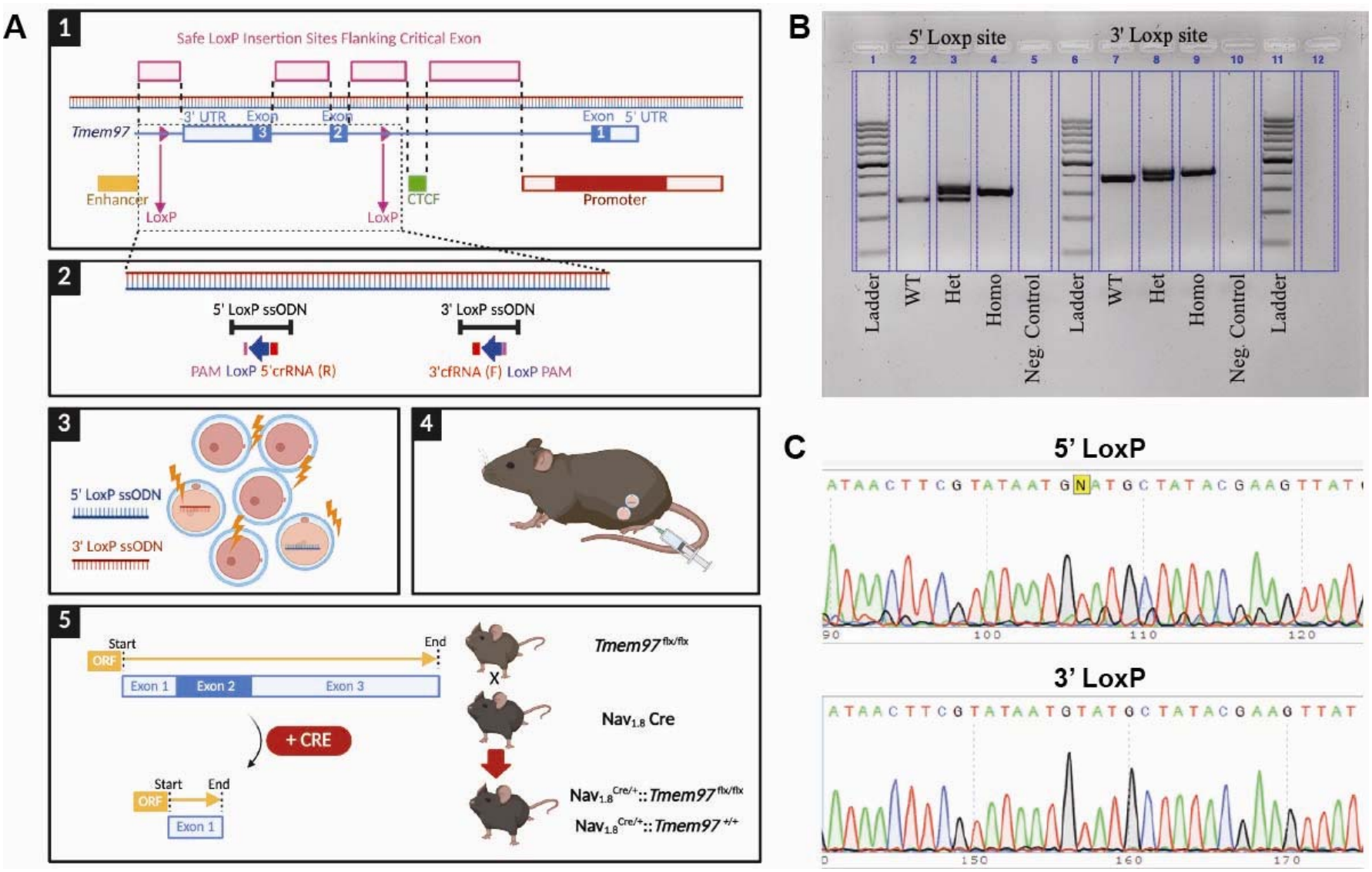
Schematic diagram of generating conditional nociceptor-specific *Tmem97* KO mice. **(A)** Illustration summarizes the flow of transgenic mice generation using CRISPR/Cas9 based genetic modification to insert LoxP sites flanking exon 2 in the *Tmem97* gene and crossing these mice with Nav1.8 Cre recombinase mice. **(B)** The image of gel electrophoresis of PCR genotype product and **(C)** chromatograms of a founder mouse using Sanger sequencing are shown.

**Supplemental Figure 3.**
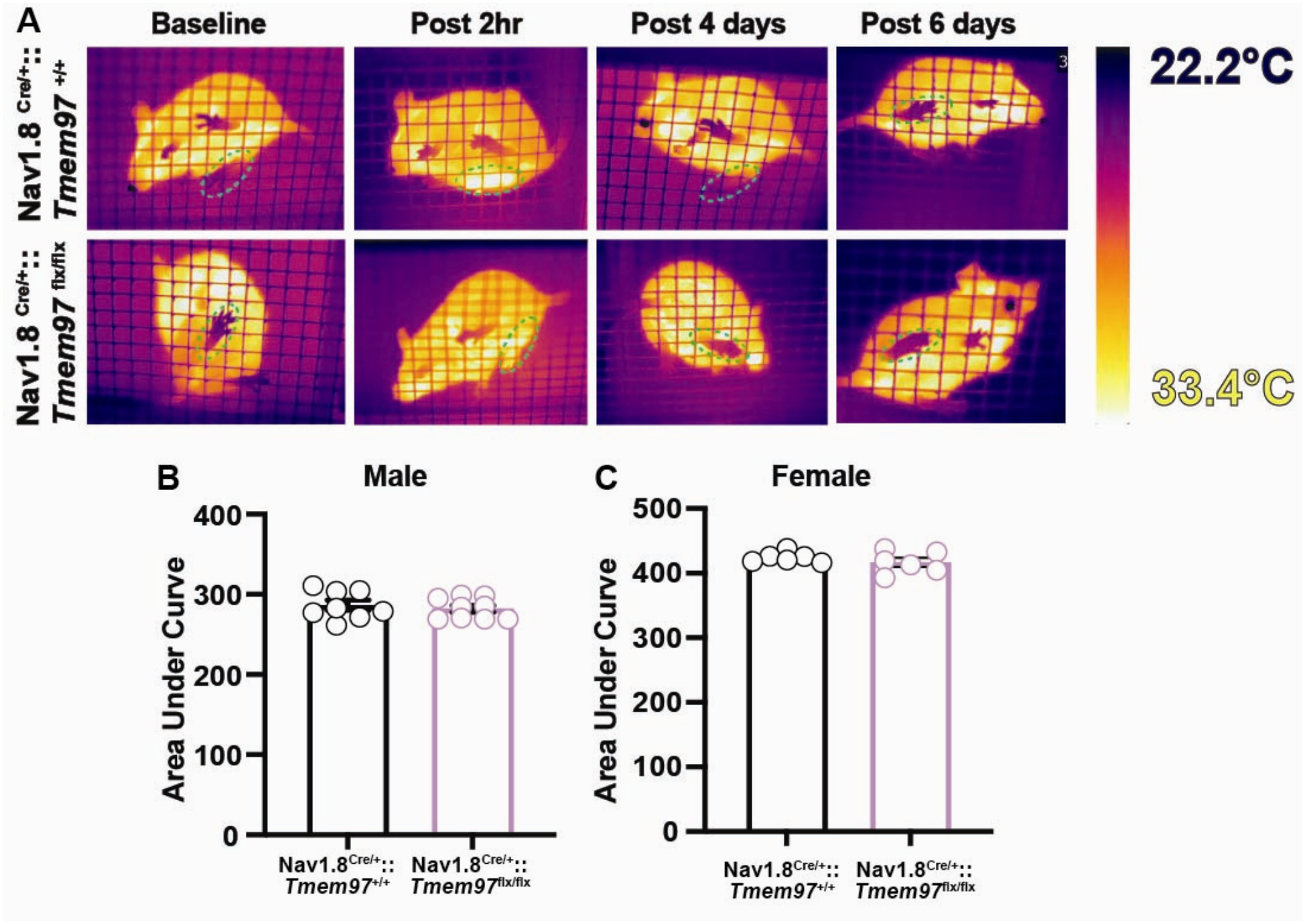
Inflammation resolution is unaffected by nociceptor-specific *Tmem97* deletion. **(A)**Thermal imaging of hind paws (green dotted circle) following intraplantar CFA injection shows baseline paw temperature (24°C ± 2°C) and with the highest peak at 33°C ± 2°C post 2-hour CFA injection and returning to baseline within 6 days, regardless of genotype. The effect size was calculated by area under the curve (AUC) the change in paw temperature over 6 days. No significant genotype difference was observed in **(B)** male or **(C)** female mice. [Unpaired t-test] Values are mean ± SEM.

**Supplemental Figure 4.**
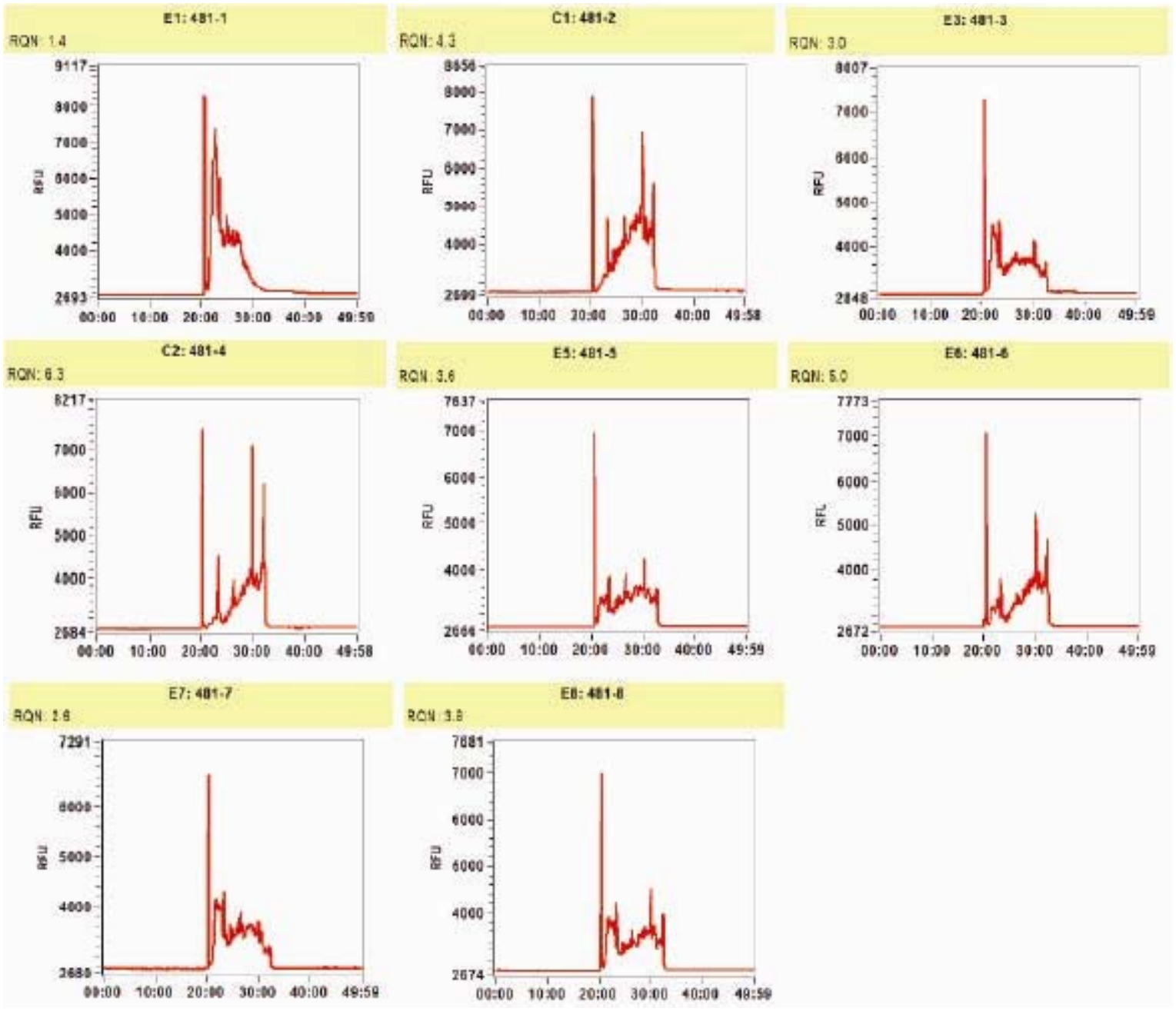
RNA integrity was assessed using the Fragment Analyzer 5200 (Agilent) at the UT Dallas Genome Center. To ensure all samples meet stringent QA/QC thresholds, samples #2 and #4 underwent an additional round of DNase I treatment to remove residual genomic DNA prior to library preparation.

## Supplemental Tables

**Supplemental Table 1.** Summary of QA/QC using the Fragment Analyzer 5200 includes RNA quality number (RQN), 28S/18S ratio of ribosomal RNA, total RNA concentration and contamination of genomic DNA.

| **Sample ID** | **Sex** | **Genotype** | **Treatment** | **RQN** | **28S/18S** | **Qubit conc. (ng/µl)** | **% gDNA** |
|---|---|---|---|---|---|---|---|
| 481-1 | Male | WT | D+30 post CFA | 1.4 | 0 | 159 | 1.7 |
| 481-2 | Male | cKO | D+30 post CFA | 4.3 | 0.5 | 200 | 0 |
| 481-3 | Male | cKO | No CFA | 3 | 0.6 | 114 | 1.2 |
| 481-4 | Male | WT | No CFA | 6.3 | 0.4 | 137 | 0 |
| 481-5 | Female | WT | D+30 post CFA | 3.6 | 0.6 | 123 | 0.1 |
| 481-6 | Female | cKO | D+30 post CFA | 5 | 0.5 | 125 | 0.1 |
| 481-7 | Female | WT | No CFA | 2.6 | 1.9 | 128 | 0 |
| 481-8 | Female | cKO | No CFA | 3.8 | 0.7 | 112 | 0 |

