## Supplementary figures and images for "The Sigma-2 receptor/TMEM97 contributes to resolution of inflammatory pain in the sensory neurons"

### Supplemental Figure 1. Inflammation resolution is unaffected by global Tmem97 deletion.

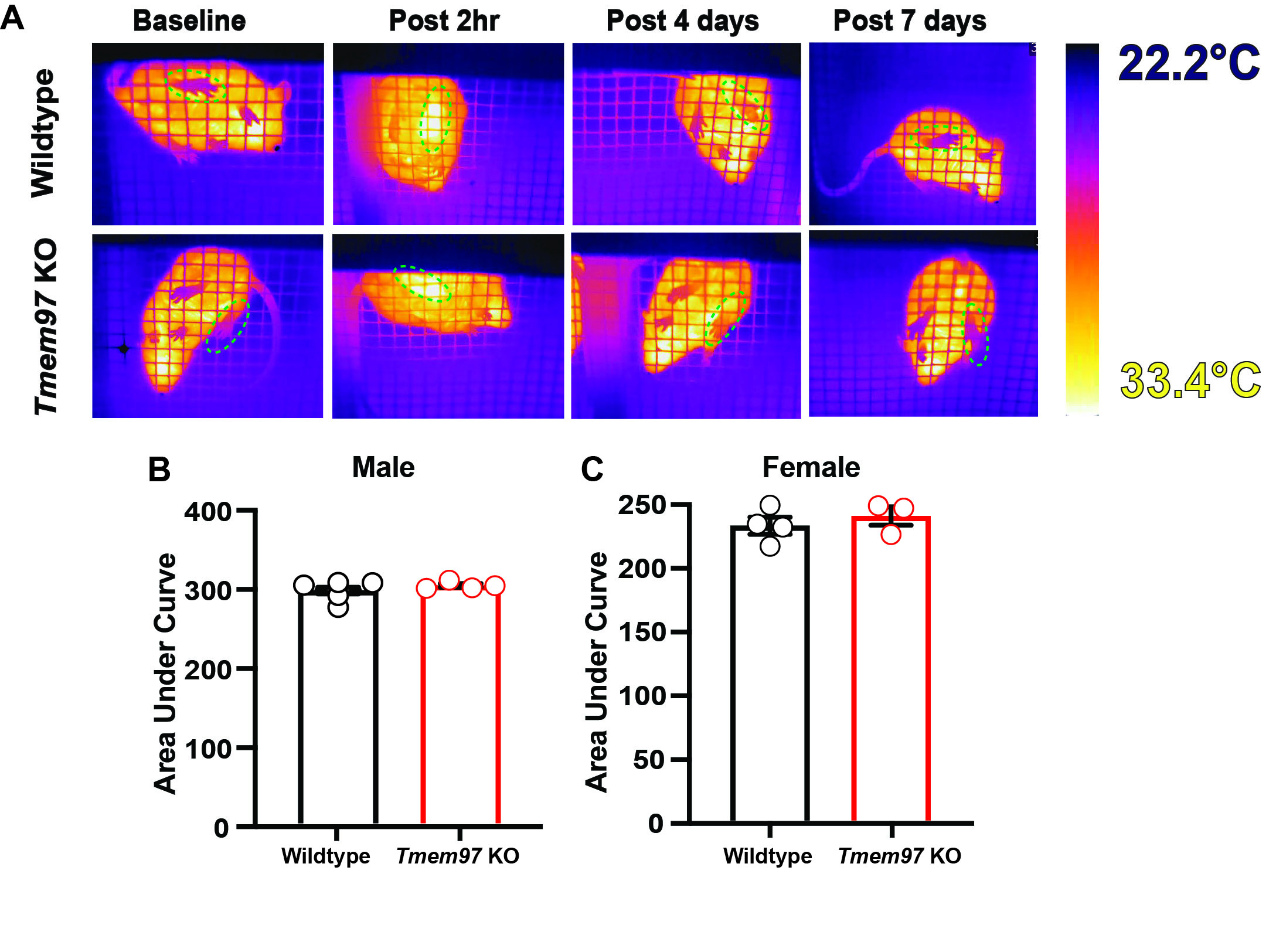

### Supplemental Figure 2. Schematic diagram of generating conditional nociceptor-specific Tmem97 KO mice.

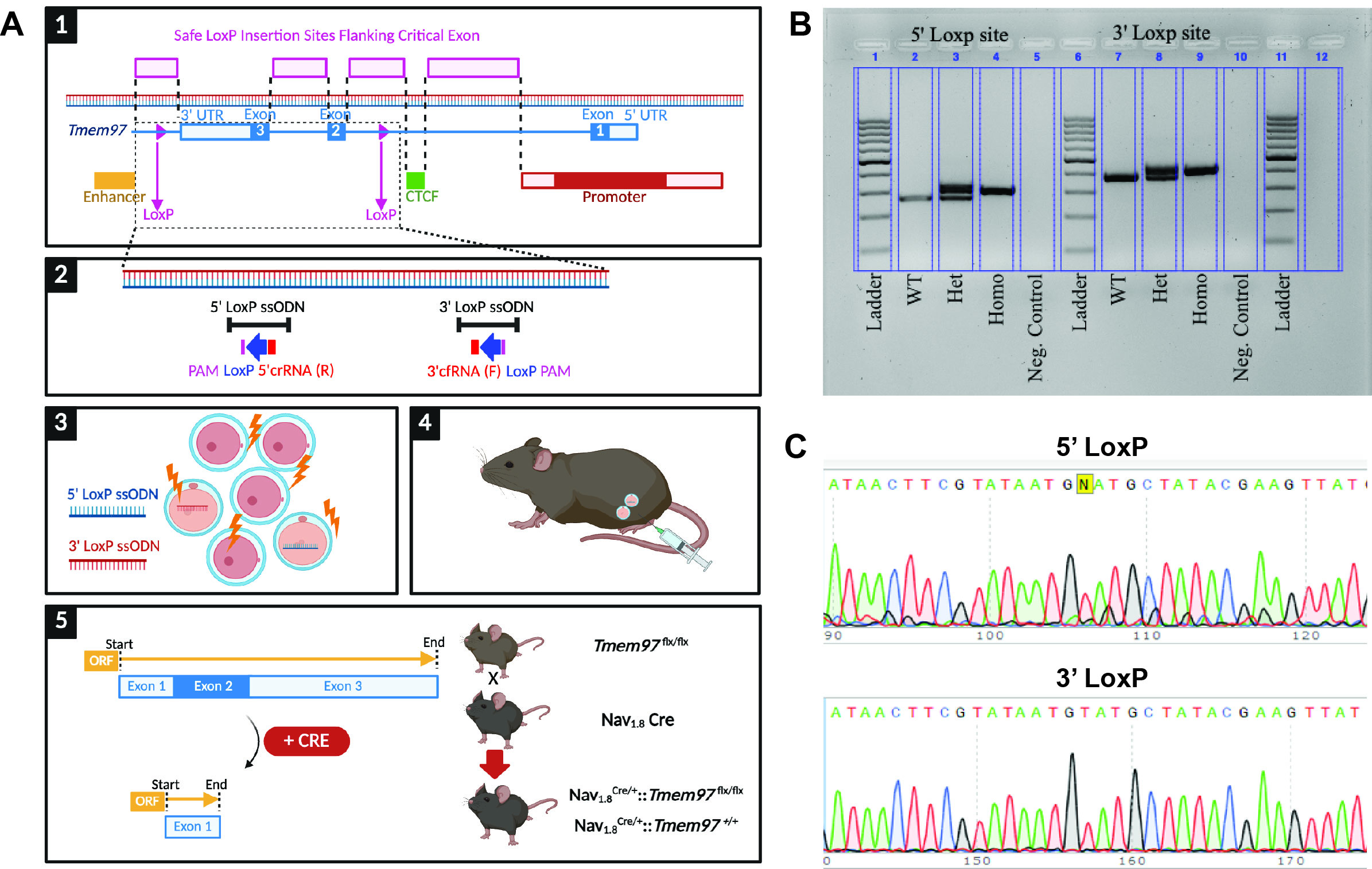

### Supplemental Figure 3. Inflammation resolution is unaffected by nociceptor-specific Tmem97 deletion.

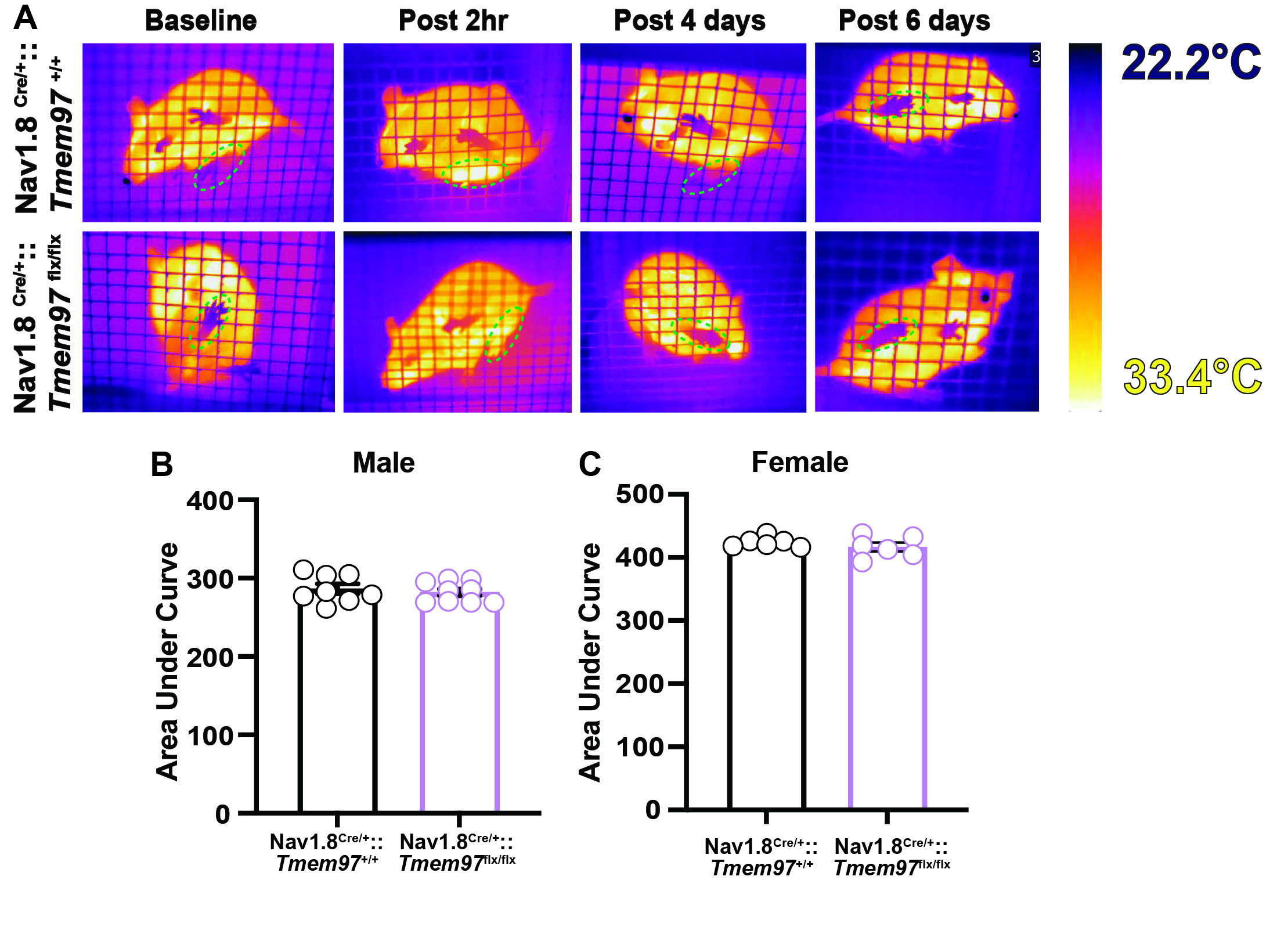

### Supplemental Figure 4. RNA integrity was assessed using the Fragment Analyzer 5200 (Agilent) at the UT Dallas Genome Center.

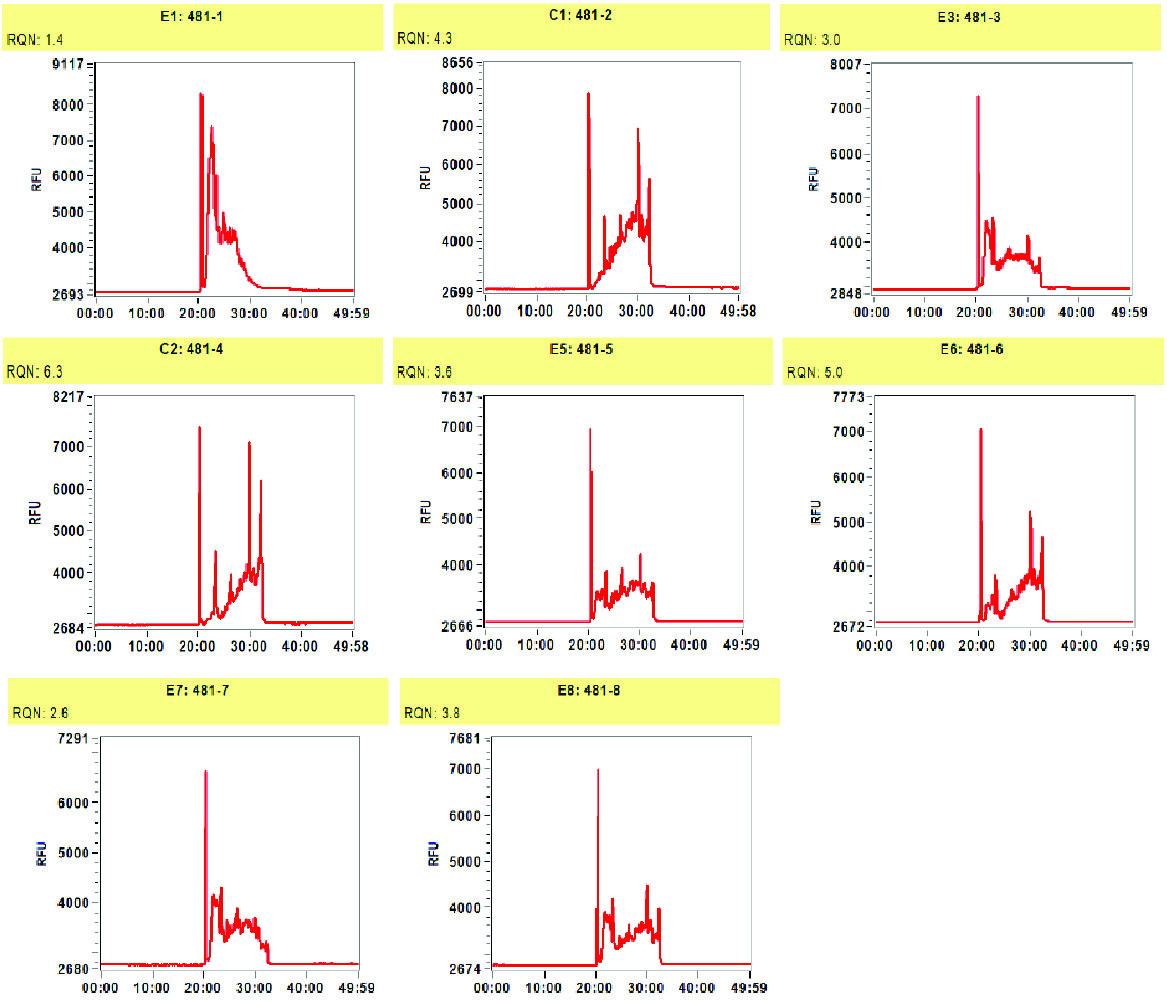
